# Binding to homotypic motif clusters and differential chromatin remodeling diversifies the activity of posterior HOX transcription factors

**DOI:** 10.64898/2026.12.22.776110

**Authors:** Omar Al Qassab, Henry F. Thomas, Jianyu Yang, Finnegan Clark, Dipankar Mondal, Shaun Mahony, Timothée Lionnet, Esteban O. Mazzoni

## Abstract

Despite high conservation, transcription factor (TF) paralogs can specify distinct cellular identities; the mechanisms underlying their functional diversification remain unclear. Here, we show that the posterior HOX TF paralogs HOXC10 and HOXC13 recognize an identical DNA motif, yet preferentially bind distinct genomic regions: HOXC10 binds regions with few motifs in accessible chromatin, whereas HOXC13 preferentially targets motif-rich regions in both accessible and inaccessible chromatin. The genome-wide binding is strongly influenced by the DNA-binding homeodomain which also controls the frequency of chromatin binding. However, the homeodomain is neither sufficient for recapitulating HOXC13’s exceptionally long-lived chromatin binding nor for remodeling chromatin. Only the combination of HOXC13 homeodomain and intrinsically disordered N-terminus leads to chromatin remodeling and induces a HOXC13-like transcriptional response. Thus, the TF paralogs HOXC10 and HOXC13 diversified their genomic targets, their chromatin association dynamics and their remodeling activity to fulfill unique biological functions despite recognizing an identical DNA motif.

## INTRODUCTION

Transcription factors (TFs) are master regulators of cellular identity^1,2^. They interpret genomic sequences by recognizing specific DNA motifs and regulating the expression of nearby target genes^1^. Different TFs typically recognize different DNA motifs, allowing them to control distinct target genes and initiate unique gene expression programs^3^. However, paralogous members of the same TF family often share highly conserved DNA-binding domains (DBDs) and recognize overlapping DNA motifs^4–6^, but despite this they can have distinct biological functions and specify different cellular identities

A prominent example of this phenomenon is provided by the HOX TFs^7–9^. HOX TFs pattern the anterior-posterior axis during development and induce distinct cellular identities, despite sharing a highly conserved, approximately 60-amino-acid DNA-binding homeodomain and recognizing similar AT-rich core motifs^4,7–11^. This so-called HOX paradox is especially evident in the case of mammalian posterior HOX TFs (HOX9-HOX13) that derive from a single ancestor and recognize identical DNA motifs, yet fulfil unique biological functions. For example, HOXC10 contributes to lumbar motor-neuron identity^12^, whereas HOXC13 contributes to caudal vertebral patterning^13^ and has been implicated in limiting posterior axial growth^14,15^.

The differential ability to bind to inaccessible chromatin offers a potential explanation for the HOX paradox: While some posterior HOX TFs (HOXC10, HOXA11) exclusively bind to accessible chromatin, others act as pioneer TFs (HOXA13, HOXC13, HOXD13) and have the ability to bind to and in some cases also remodel inaccessible chromatin^10,16^. Although the ability to engage inaccessible chromatin expands the repertoire of potential binding sites for pioneer TFs, it does not explain why pioneer HOX TFs fail to occupy the accessible sites that contain their core motif and can be bound by non-pioneer HOX TFs. It also remains unclear what distinguishes motif occurrences in inaccessible chromatin that are bound by pioneer HOX TFs from those that are not bound. These observations raise the possibility that alongside chromatin accessibility, sequence features beyond the core motif contribute to the distinct genomic targeting of HOX TFs.

The ability to engage inaccessible chromatin may also depend on how TFs explore the nucleus and interact with chromatin^17–19^. For example, the *Drosophila* GAF pioneer factor binds to chromatin for extended periods of time (residence time ∼2 min)^19^, whereas most non-pioneer TFs interact with chromatin in much more dynamic fashion (residence time ∼10 s)^20^. Other pioneer TFs sample inaccessible chromatin more frequently, either because their diffusion is confined to nucleosome-dense chromatin (FOXA2)^17^ or because they preferentially scan inaccessible chromatin to find their target binding sites (FOXA1, SOX2)^18^. However, these studies compared TFs from various families with different sequence composition and domain structures. Thus, we currently do not understand the molecular mechanisms that diversify the pioneer activity of two highly conserved TF paralogs.

Previous studies have identified protein domains that are critical for pioneer TF activity^21–23^, but the quantitative contributions of individual protein domains to pioneer activity remain unresolved. HOX TFs contain a structured, DNA-binding homeodomain (HD), a short, poorly characterized C-terminus and an intrinsically disordered N-terminus^24–26^. While previous studies have shown that HD and C-terminus together are sufficient for the binding of the pioneer HOXC13 to inaccessible chromatin^10^, the role of the N-terminal intrinsically disordered region (IDR) for the regulatory consequences of binding is less well understood. IDRs are often responsible for transcriptional activation or repression and mediate interactions with co-factors^27–30^. They can also affect chromatin-binding and shape the selection of target sites in the genome^31–34^. It remains unclear whether the same protein domains govern binding to inaccessible chromatin, chromatin-binding dynamics, and subsequent remodeling in homeodomain TFs, or whether these functions depend on distinct domain contributions.

Here, we systematically dissect the molecular determinants of functional diversification between the posterior HOX TFs HOXC10 and HOXC13. HOXC10 preferentially occupies accessible regions containing few TTTA motifs, whereas HOXC13 preferentially binds homotypic motif clusters in both accessible and inaccessible chromatin. The apparent preference of HOXC13 for inaccessible chromatin largely reflects the enrichment of these motif clusters in inaccessible regions. The HOXC13 HD increases the frequency, but not the duration of HOX chromatin binding, and is the primary determinant of motif-cluster preference and binding to inaccessible chromatin. However, only the combination of the HOXC13 HD and N-terminus is sufficient for chromatin remodeling at inaccessible sites and for eliciting a global transcriptional response similar to full-length HOXC13. Together, our results identify differential binding to homotypic motif clusters as a novel mechanism diversifying the activity of paralog TFs, and reveal that genomic target selection, chromatin-binding dynamics, and regulatory activity after binding can be tuned separately to diversify posterior HOX TF function.

## RESULTS

### A controlled posterior neural differentiation system recapitulates differential binding of HOXC10 and HOXC13 to inaccessible chromatin

In embryoid body (EB)-derived rostral motor neurons (MNs), HOXC10 primarily occupies accessible chromatin, whereas HOXC13 mostly binds to regions in inaccessible chromatin^10^. However, it remains to be determined whether these binding differences depend on the cellular context, or whether they are intrinsic to the HOX proteins themselves. We therefore asked whether the two factors HOXC10 and HOXC13 would retain their distinct binding behavior in NMP-derived MNs, a cell type that more closely models posterior neural development and that is patterned by posterior HOX TFs in the developing embryo^35^.

We used an established protocol^36,37^ to differentiate mouse embryonic stem cells (mESCs) into neuromesodermal progenitors (NMPs), followed by addition of retinoic acid (RA) and Smoothened agonist (SAG) on day 3 to induce spinal neuronal identity (Fig. 1A). Immunofluorescence and transcriptome profiling of uninduced cells confirmed the expected progression of developmental markers^36,37^: SOX2 protein was present throughout the differentiation, consistent with its expression in pluripotent cells, NMPs and neural progenitor cells, whereas other pluripotency markers decreased as cells acquired an NMP identity (Fig. 1B,C and Fig. S1A). T/Brachyury and other NMP-associated markers were expressed at the NMP stage^36,37^, and RA/SAG treatment initiated the neuronal differentiation program^37^ (Fig. 1B,C and Fig. S1A). Importantly, these cells expressed HOX genes through *Hoxc9* but not endogenous *Hoxc10* or *Hoxc13* (Fig. 1D), providing a posterior neural context in which the activities of exogenous HOXC10 and HOXC13 can be examined without endogenous HOXC10 or HOXC13.

**Figure 1:**
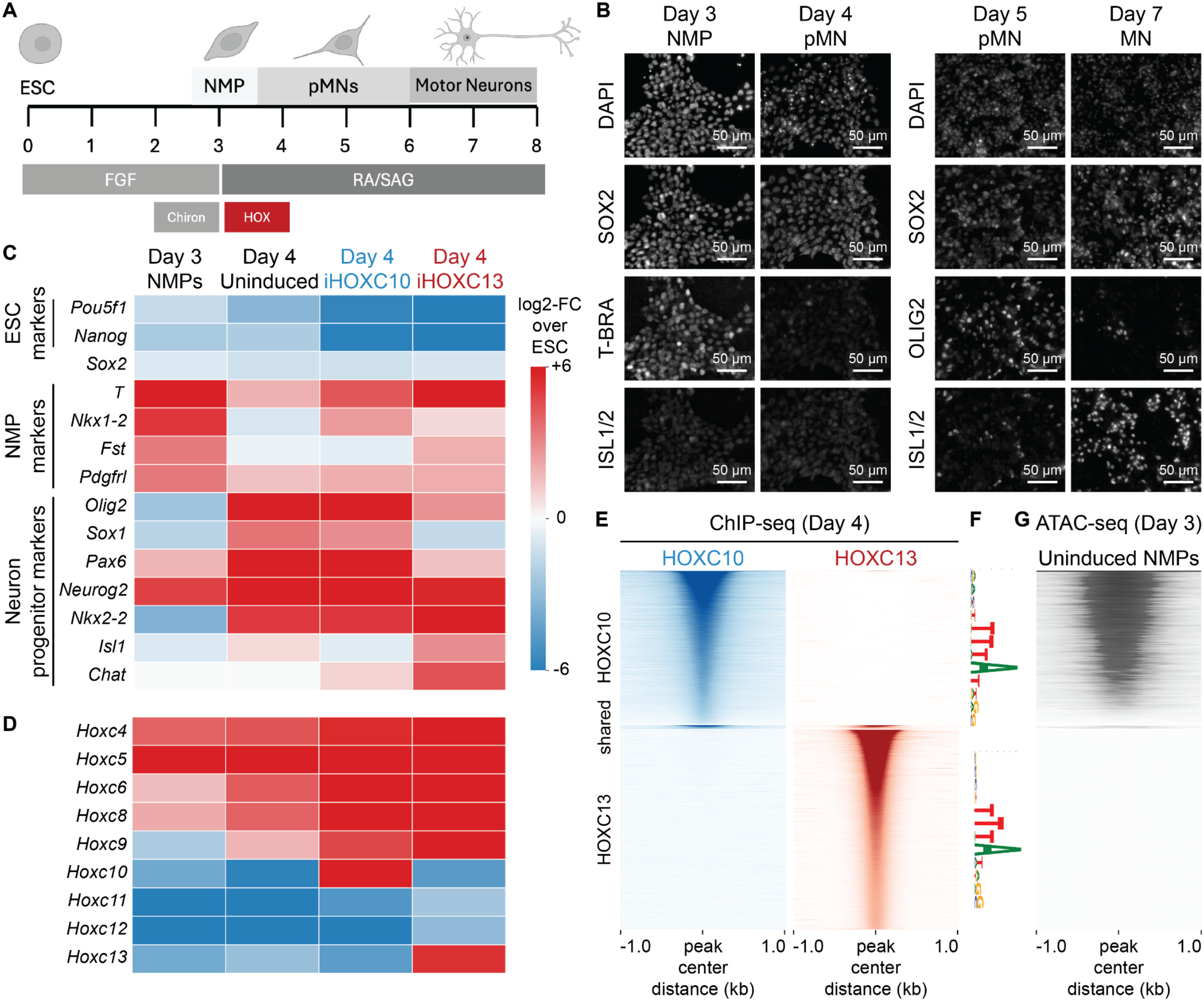
Differentiation and genomic binding of inducible HOXC10 and HOXC13. A) Schematic of mouse embryonic stem cell (ESC) differentiation through neuromesodermal progenitors (NMPs) and motor neuron progenitors (pMNs) into motor neurons (MNs). FGF, fibroblast growth factor; RA, retinoic acid; SAG, Smoothened agonist. Halo-tagged HOXC10 or HOXC13 was induced with doxycycline for 24 h on day 3. (B) Immunofluorescence images showing DAPI and the indicated lineage markers at days 3, 4, 5 and 7. Scale bars, 50 µm. (C,D) RNA-seq heatmaps showing the log2-fold change in expression over ESCs for lineage-marker genes (C) and *Hoxc* genes (D) in day 3 NMPs and day 4 uninduced, HOXC10-induced and HOXC13-induced cells. Uninduced cells express endogenous *Hoxc* genes through *Hoxc9*; induced HOXC10 and HOXC13 signals include the respective transgenes. (E) ChIP-seq heatmaps showing HOXC10 (blue) and HOXC13 (red) binding at sites categorized as HOXC10 unique (n = 15,033), shared (n = 364) or HOXC13 unique (n = 19,637). Each row represents a genomic region centered on a peak, displayed over ±1 kb; n denotes the number of genomic regions in each group. (F) Sequence logos associated with the binding-site groups. (G) NMP ATAC-seq signal (before induction) at the corresponding regions, shown in grayscale. Heatmaps in (E) and (G) are sorted by HOXC10 (top “HOXC10” and middle “shared” panel) or HOXC13 (bottom “HOXC13” signal) ChIP-seq signal.

**Figure S1:**
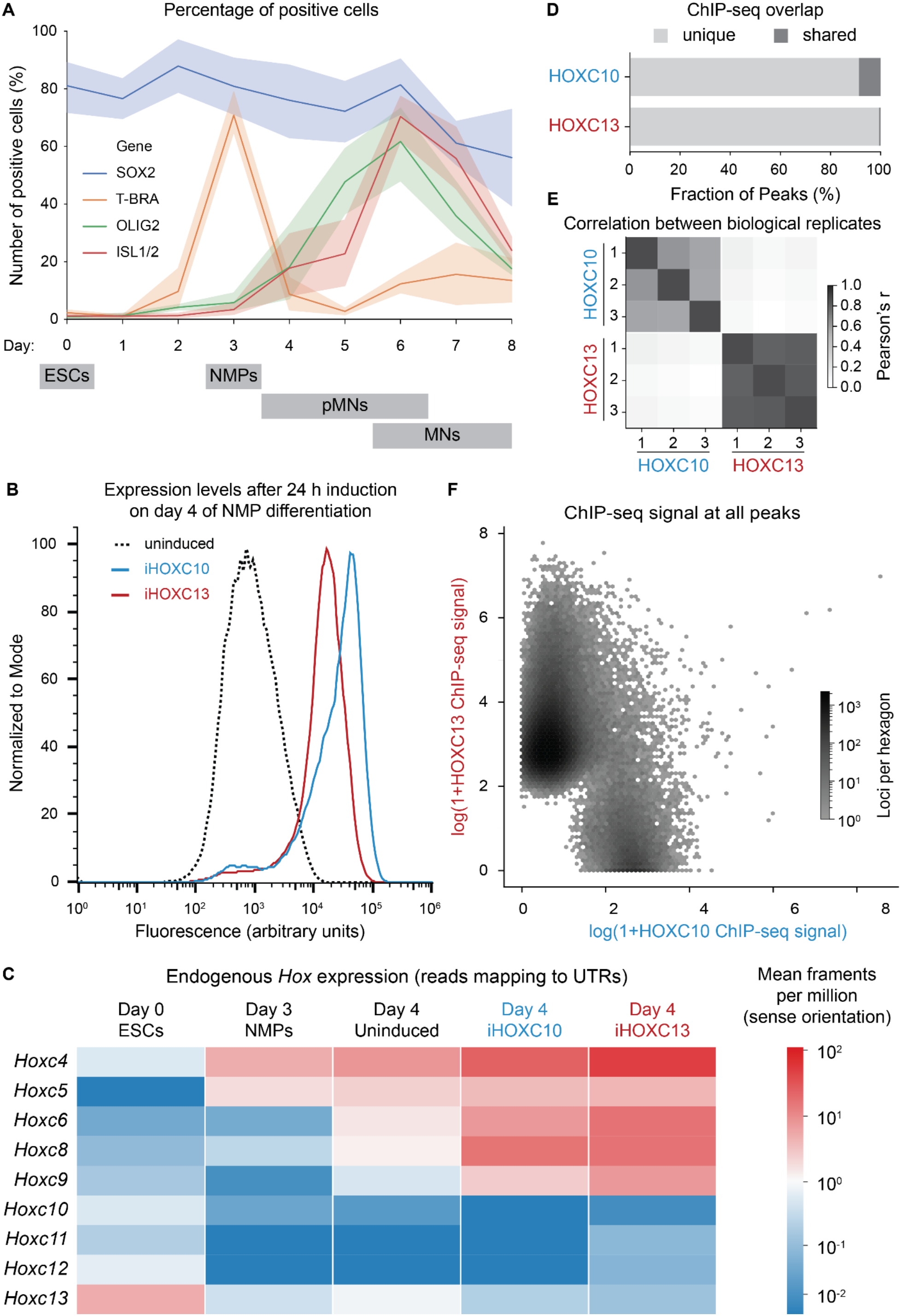
Differentiation markers and HOXC10 and HOXC13 ChIP comparison. (A) Percentage of cells positive for SOX2 (blue), T-BRA (orange), OLIG2 (green) or ISL1/2 (red) across days 0–8 of differentiation. Shading indicates 95% confidence interval. (B) Expression levels after 24h induction on day 4 of NMP differentiation as measured by FACS. (C) Expression levels of endogenous *Hoxc* genes as measured by quantifying RNA-seq reads mapping to the untranslated regions (UTRs) that are not present on the *Hoxc10* or *Hoxc13* transgenes. UTR reads are detected for *Hoxc* genes up to *Hoxc9*, but not for *Hoxc10*-*Hoxc13*, indicating that the increase in reads mapping to the *Hoxc10* or *Hoxc13* gene body in Fig 1D represent induction of the transgenes without affecting endogenous *Hoxc10* or *Hoxc13* expression. (D) Fractions of HOXC10 (n=15,370 peaks) and HOXC13 (n=210,640 peaks) ChIP-seq peaks classified as unique (light gray) or shared (dark gray). (E) Pearson correlation matrix of ChIP-seq signal for three independent biological replicates per parental factor. (F) Hexagonal-bin plot comparing log(1 + ChIP-seq signal) for HOXC10 and HOXC13 at all peaks. Grayscale indicates the number of loci per hexagon on a logarithmic scale.

After validating the differentiation system, we generated inducible mESC cell lines^38^ carrying a single copy of N-terminally Halo-tagged HOXC10 or HOXC13. Cells were differentiated to NMPs and treated with doxycycline together with RA and SAG for 24 h. Doxycycline induced the corresponding transgene without inducing endogenous *Hoxc10* or *Hoxc13* and expression of the Halo-tagged factors was confirmed by RNA-seq and flow cytometry (Fig. 1D and Fig. S1B,C). Thus, this system provides a defined developmental context and induction window in which cells experience either HOXC10 or HOXC13 activity.

We next asked whether HOXC10 and HOXC13 retained their different preferences for accessible and inaccessible chromatin in these developmentally relevant progenitors. ChIP-seq with an anti-Halo antibody after 24 hours (h) of doxycycline treatment showed that HOXC10 and HOXC13 occupied largely distinct genomic regions, with limited overlap between their binding sites (Fig. 1E and Fig. S1D-F). *De novo* motif discovery recovered similar TTTA-centered motifs from both peak sets similar to the core motifs expected for these factors^4,10^ (Fig. 1F). As observed in rostral MNs^10^, HOXC10-bound regions were enriched in chromatin that was accessible before induction, whereas HOXC13 primarily bound regions that were initially inaccessible (Fig. 1G). This difference is unlikely to be explained simply by higher HOXC13 abundance: both factors were expressed from single-copy transgenes, and HOXC13 was expressed at slightly lower levels than HOXC10 under the conditions analyzed (Fig. S1B).

Together, this characterization of HOXC10 and HOXC13 in a developmentally relevant cell type shows that their differential binding to accessible and inaccessible chromatin is an intrinsic property of the respective proteins and does not depend on the cellular context.

### HOXC13 has a larger fraction of very long-lived chromatin-binding events

Since some pioneer TFs bind their target times for extended periods^19^, we asked whether HOXC10 and HOXC13 also differ in the kinetics of their chromatin interactions. To quantify the fraction of chromatin-bound molecules for each factor, we initially set up single-molecule tracking (SMT) in mESCs induced for 24 h to express Halo-HOXC10, Halo-HOXC13, or the controls Halo-NLS and H2B-Halo. Cells were labeled with bright photoactivatable Halo ligands and imaged every 10 ms, allowing us to estimate the diffusion coefficients of individual molecules and thus distinguish freely diffusing molecules from slowly moving, chromatin-bound molecules (Fig. 2A). As expected, most H2B-Halo molecules were chromatin-bound, whereas Halo-NLS molecules were predominantly diffusive (Fig. 2B,C). HOXC10 and HOXC13 behaved differently: a large fraction of HOXC13 molecules was chromatin-bound, whereas most HOXC10 molecules were freely diffusing (Fig. 2B,C). Consistent with the interpretation that the slow-moving population represents chromatin-associated TFs, DNA-binding-deficient homeodomain mutants of HOXC10 and HOXC13 had strongly reduced bound fractions compared to their WT counterparts (Fig. S2A). The chromatin-bound fraction measured in individual cells was independent of the expression levels of the Halo-TF fusion (Fig. S2B). Performing SMT in NMP-derived motor MNs was more challenging due to higher fluorescence background. As a result the quantification of the chromatin-bound fraction was less robust than in ESCs (Fig. 2C, S2C). However, we did observe similar trends in both cell types, and thus decided to perform all remaining SMT experiments in ESCs.

**Figure 2:**
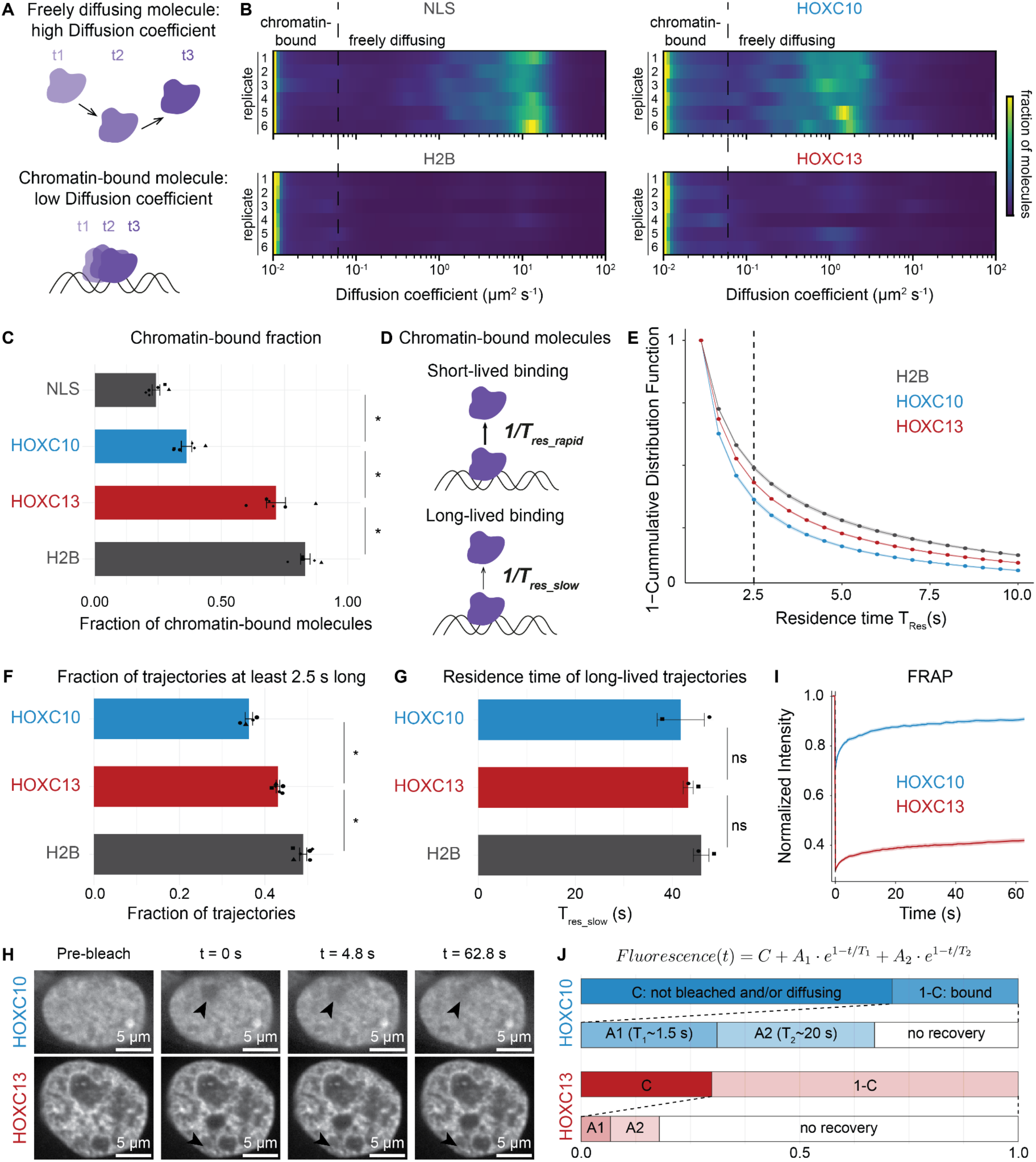
HOXC13 has a larger fraction of long-lived chromatin binding events than HOXC10. (A) Scheme depicting how freely diffusing and chromatin-bound molecules can be distinguished based on their diffusion coefficients. (B) Distribution of diffusion coefficients inferred from fast SMT experiments in mESCs. The dashed vertical line indicates the threshold that was used to distinguish freely diffusing from chromatin-bound molecules. (C) Quantification of the percentage of chromatin-bound molecules in mESCs. Bars show the average value across replicates (n=6) +/- 1 Standard Error of the Mean (SEM). Two-sided Welch’s t-tests were performed to evaluate statistical significance, and corrected for multiple testing with the Holm-Bonferroni method. Stars indicate adjusted p-values under 0.05. (D) Scheme depicting two classes of chromatin-binding events: short-lived events with short binding and low residence time T_res_rapid_ and longer-lived events with longer binding and higher residence time T_res_slow_. (E) Survival curves depicting the duration of chromatin binding events measured by slow SMT in widefield configuration in mESCs. Curves are averaged across replicates (n=6 for H2B and HOXC13, n=4 for HOXC10), and the ribbon depicts the average value +/- 1 SEM. The x-axis is truncated to the first 10 s to clearly show the differences between the different cell lines. The dashed vertical line indicates the percentage of trajectories that are at least 2.5 s long. (F) Quantification of the percentage of trajectories that are at least 2.5 s long in mESCs. Bars show the average value across replicates (n=6 for H2B and HOXC13, n=4 for HOXC10) +/- 1 Standard Error of the Mean (SEM). Two-sided Welch’s t-tests were performed to evaluate statistical significance, and corrected for multiple testing with the Holm-Bonferroni method. Stars indicate adjusted p-values under 0.05. (G) Residence time of long-lived chromatin-binding events as measured by SMT in HILO configuration in mESCs. Bars show the average value across replicates (n=2) +/- 1 Standard Error of the Mean (SEM). Two-sided Welch’s t-tests were performed to evaluate statistical significance, and corrected for multiple testing with the Holm-Bonferroni method. Stars indicate adjusted p-values under 0.05. In (C,E,F), n denotes the number of independent biological replicates. Within each replicate, all trajectories from all nuclei were pooled and analyzed together. (H-J) FRAP characterizing the quick recovery of a bleached area in mESCs. (H) depicts representative example images of a nucleus expressing either Halo-HOXC10 or Halo-HOXC13 before bleaching, immediately after bleaching, 4.8 s after bleaching and at the end of the acquisition 62.8 s after bleaching. The black arrow marks the bleached area. (I) shows the average recovery curve normalized to the pre-bleach intensity and corrected for photo-bleaching during image acquisition, averaged across all nuclei from all replicates of the experiment (n=90). The ribbon depicts the average value +/- 1 SEM. (J) shows the results of modeling the recovery curves with a bi-exponential. C represents a mixture of molecules that were not bleached and that recovered very quickly before acquisition of the first image post-bleach, presumably because they are freely diffusing. Thus, 1-C represents bound molecules. A1, A2 and the fraction of molecules not described by the bi-exponential fit were normalized to 1-C, so that we can report relative fractions of bound molecules with quick (A1), slow (A2) and no recovery. For all parameters, median values of 1,000 bootstrap iterations are shown. See Fig. S2 for statistical testing and additional plots.

**Figure S2:**
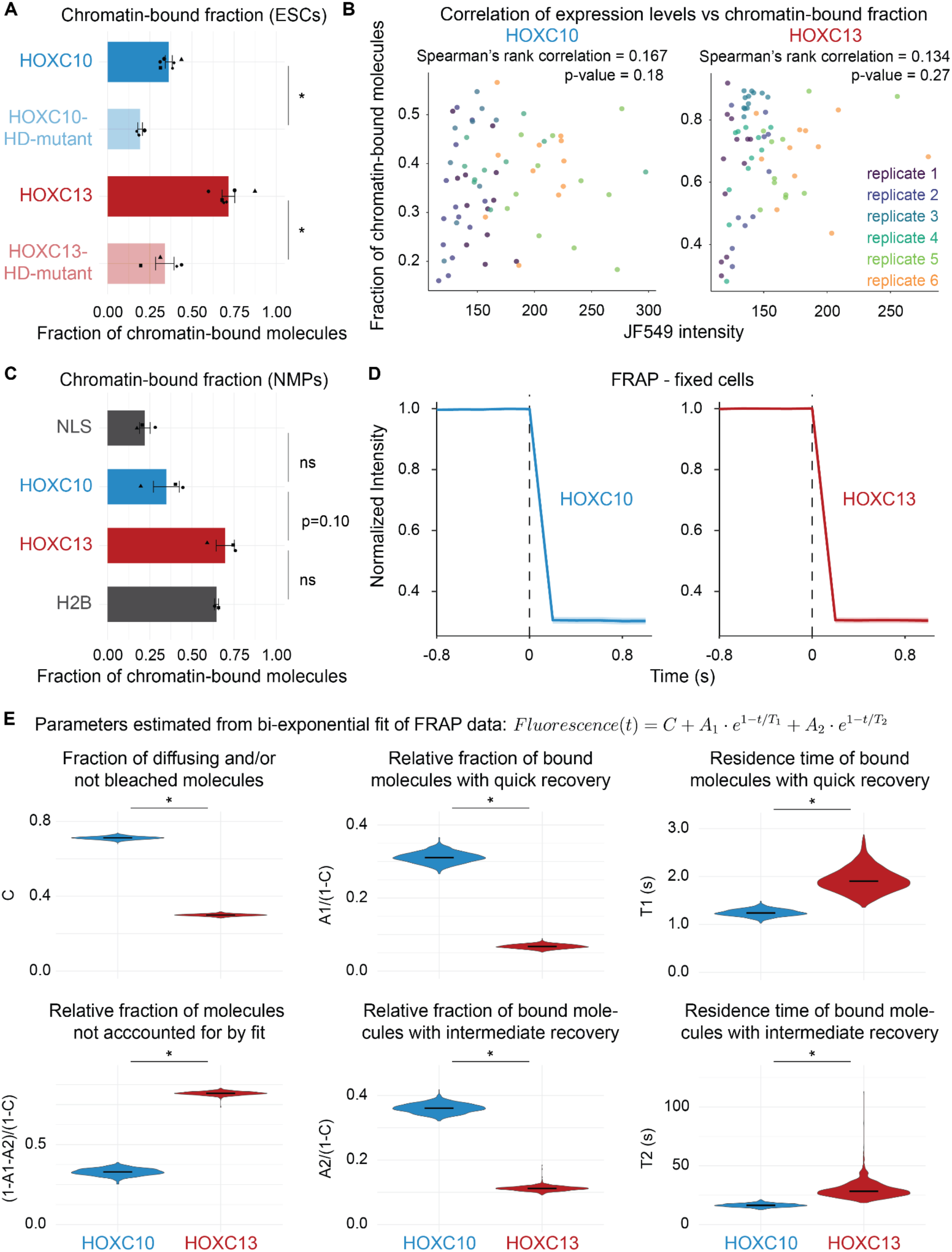
HOXC13 has a larger fraction of long-lived chromatin binding events than HOXC10. (A) Quantification of the percentage of chromatin-bound molecules for HD mutants in mESCs. Bars show the average value across replicates (n=6 for HOXC10 and HOXC13, n=4 for HOXC13 HD mutant, n=3 for HOXC10 HD mutant) +/- 1 Standard Error of the Mean (SEM). Two-sided Welch’s t-tests were performed to evaluate statistical significance, and corrected for multiple testing with the Holm-Bonferroni method. Stars demarcate adjusted p-values under 0.05. (B) Scatter plot showing the chromatin-bound fraction derived from all trajectories in a given nucleus vs the JF549 intensity per pixel of that nucleus for HOXC10 and HOXC13 in mESCs. The color of the dots depicts the replicate number. (C) Quantification of the percentage of chromatin-bound molecules in NMP-derived MNs. Bars show the average value across replicates (n=2 for H2B-Halo, n=3 for remaining cell lines) +/- 1 Standard Error of the Mean (SEM). Two-sided Welch’s t-tests were performed to evaluate statistical significance, and corrected for multiple testing with the Holm-Bonferroni method. Stars demarcate adjusted p-values under 0.05. In (A,C), n denotes the number of independent biological replicates. Within each replicate, all trajectories from all nuclei were pooled and analyzed together. (D) Average FRAP recovery curve in fixed mESCs expressing Halo-HOXC10 or Halo-HOXC13, normalized to the pre-bleach intensity, corrected for photo-bleaching during image acquisition and averaged across all nuclei included in the experiment (n=45). The ribbon depicts the average value +/- 1 SEM. (E) Results of bootstrapping analysis of the bi-exponential fit modeling the FRAP recovery curves. Violin plots show the spread of parameters derived from 1,000 bootstrap iterations. The bold horizontal line depicts the median value of all iterations. The distribution of bootstrap parameters was used for statistical testing (see Methods), and p-values were corrected with the Holm-Bonferroni method. Stars indicate adjusted p-values lower than 0.05.

The higher chromatin-bound fraction of HOXC13 could arise because HOXC13 associates with chromatin more frequently, remains bound for longer, or both. To distinguish these possibilities, we first compared the persistence of chromatin-bound molecules. Cells expressing Halo-HOXC10, Halo-HOXC13, or H2B-Halo were imaged with long exposures (500-ms), which blurs out freely diffusing molecules while stationary, chromatin-bound molecules remain visible as distinct single-molecule spots. How long a given TF molecule can be detected before it unbinds, starts diffusing and blurs out therefore reports on the duration of chromatin-binding, although photobleaching limits the duration of events that can be measured. TF-chromatin interactions commonly include short-lived events (∼1-2 s), sometimes interpreted as chromatin-scanning interactions, and longer-lived events associated with binding at cognate sites (Fig. 2D). HOXC13 exhibited a greater percentage of long-lived binding events than HOXC10 (Fig. 2E,F), whereas the residence times of the long-lived events were approximately 40 seconds (s) for HOXC10, HOXC13, and the H2B control (Fig. 2G). These indistinguishable estimates indicate that the residence time measurement remained limited by photobleaching rather than molecular dissociation. Nevertheless, both HOXC10 and HOXC13 underwent events lasting at least approximately 40 s, longer than the residence times reported for many transcription factors^20^.

To confirm the SMT measurements, we measured fluorescence recovery after photobleaching (FRAP) kinetics for HOXC10 and HOXC13. We expected HOXC10 to recover rapidly due to its higher fraction of freely diffusing molecules. Indeed, the same photobleaching dose led to an apparent initial loss of most of HOXC13 signal at the bleached spot (∼70%), while HOXC10 lost only ∼30% (Fig. 2H,I). We confirmed that this difference was not due to variable photobleaching efficiency: in fixed HOXC10- and HOXC13-expressing cells, identical bleaching conditions led to indistinguishable initial signal loss, close to that of live HOXC13 expressing cells (Fig. S2D). Thus, the substantial recovery of HOXC10 during the interval between bleaching and acquisition of the first image (∼1s) likely reflects its high fraction of freely diffusing molecules. Since HOXC13 spends the majority of its life cycle chromatin-bound (Fig. 2B), its initial recovery is less pronounced (Fig. 2H,I).

Besides differences in the chromatin-bound fraction, SMT measurements also indicated that once bound to chromatin, HOXC13 exhibited a higher fraction of long events than HOXC10 (>2s; Fig. 2F). We thus modeled the FRAP curves with a bi-exponential fit to capture subpopulations with different recovery kinetics. In agreement with SMT, HOXC10 exhibited a larger fast recovering population (A1, ∼1-2 s) than HOXC13; conversely, most of HOXC13 fluorescence did not recover by 60s, suggesting a substantial fraction of molecules with residence times exceeding the FRAP time window (Fig. 2I,J and S2E).

Collectively, these measurements establish that HOXC10 and HOXC13 differ in their chromatin-binding kinetics. HOXC13 molecules are more likely to be chromatin bound and a larger fraction of their interactions is long lived. The maximum duration of the longest-lived events could not be resolved, however, since both proteins showed events extending to the photobleaching limit. Thus, the clearest kinetic distinction between HOXC10 and HOXC13 is the fraction of bound molecules and the percentage of long-lived binding events, rather than a measured difference in the duration of the longest-lived state.

### Preferential binding to motif clusters shapes the genome-wide binding of HOXC13

A higher percentage of long-lived binding events might enable HOXC13 to better compete with nucleosomes and thus bind its motif in inaccessible chromatin. However, such a model cannot explain why HOXC13 preferentially occupies inaccessible regions and why it does not occupy the accessible sites bound by HOXC10. We therefore asked whether sequence features beyond the core motif distinguish the genomic sites selected by the two factors.

We merged all HOXC10 and HOXC13 peaks and trained a multi-head convolutional neural network model to predict which of the two proteins binds to a given peak. In agreement with our hypothesis that there are sequence features that distinguish HOXC10 and HOXC13 binding, HOXC10 and HOXC13 binding patterns for two chromosomes held out from the training set could be predicted from sequence only (auPRC 0.81 and 0.98, respectively). Surprisingly, providing the model with NMP ATAC-seq signal did not improve the prediction (HOXC10 auPRC, 0.81 versus 0.84; HOXC13 auPRC, 0.98 versus 0.96; Fig. S3A). Thus, pre-existing accessibility did not substantially improve discrimination between HOXC10- and HOXC13-bound sites, indicating that the DNA sequence contains most of the information the model uses to distinguish their binding. Attribution analysis of the sequence-only predictions recovered a HOX/TTTA-core motif as the dominant positive pattern for both factors (Fig. S3B), similar to the motif identified by motif enrichment analysis as described above (Fig. 1F). Differential analysis between regions specifically bound by HOXC10 versus HOXC13 again recovered the shared HOX-family motif rather than a factor-specific secondary motif (Fig. S3C). However, we did find enrichment of motifs containing multiple instances of the HOX TTTA motif specifically at sites bound by HOXC13 (Fig. S3D). An analysis using the model-interpretation Fi-NeMo^39^, which identifies motif instances that contribute towards model predictions, recognized a median of one TTTA motif per HOXC10 peak and seven TTTA motifs per HOXC13 peak (Fig. S3E).

**Figure S3.**
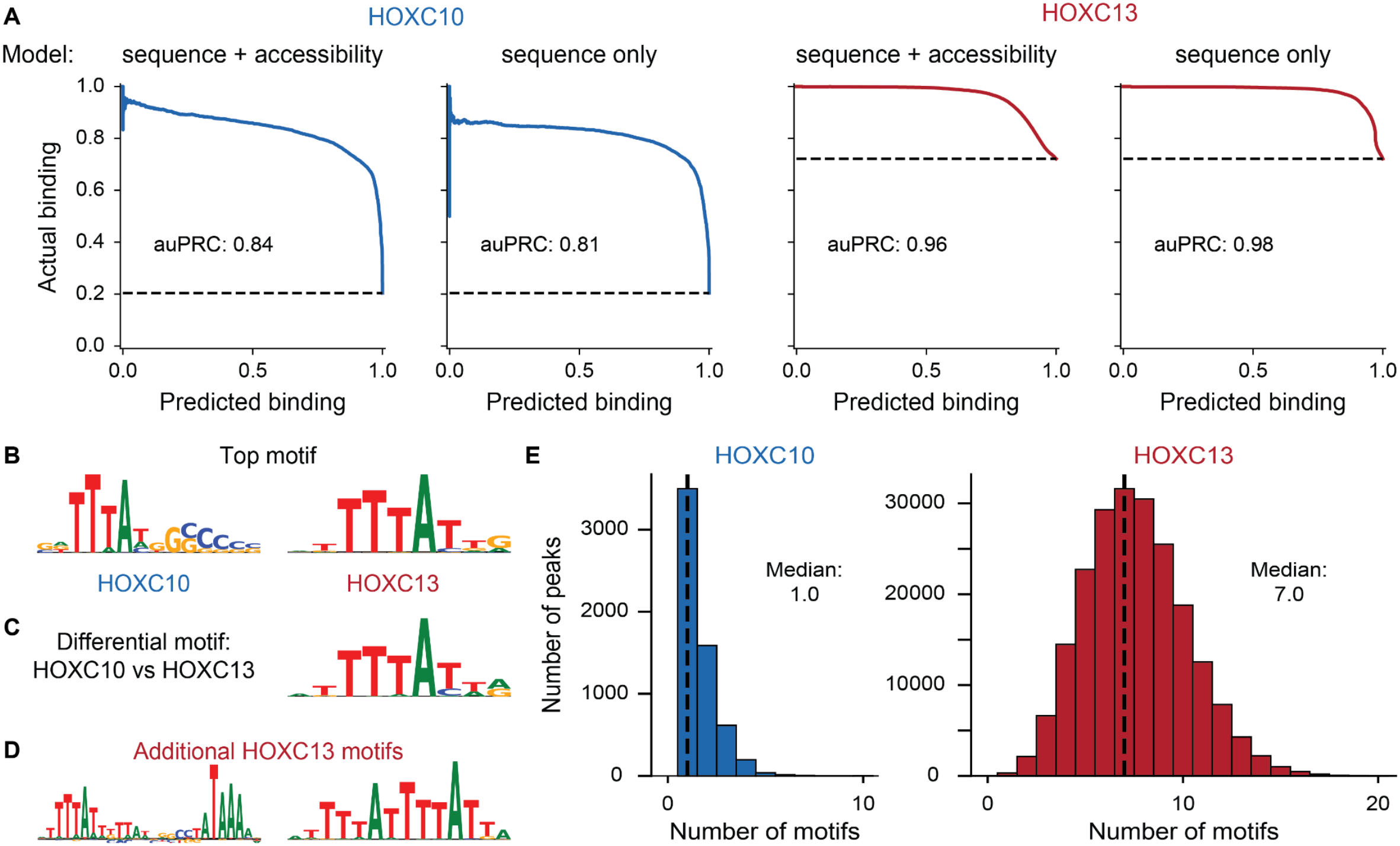
Convolutional neural network analysis of HOXC10 and HOXC13 binding sites. A) Precision-recall curves showing the performance of sequence+chromatin and sequence-only neural networks in discriminating HOXC10 and HOXC13 binding sites from non-binding sites. B) Top-ranked motif discovered by TF-MoDISco in DeepLIFT sequence attributions at HOXC10 and HOXC13 binding sites. C) Top-ranked motif discovered by TF-MoDISco in differential DeepLIFT sequence attributions discriminating HOXC13 from HOXC10 sites. D) Additional highly ranked motifs discovered by TF-MoDISco in DeepLIFT sequence attributions at HOXC13 binding sites. E) Numbers of cognate HOX motif instances identified by Fi-NeMo in DeepLIFT attributions at HOXC10 and HOXC13 binding sites.

These findings suggested that HOXC13 might preferentially recognize binding sites containing multiple instances of the core TTTA motif. To analyze HOXC10 and HOXC13 motif distribution, we focused on peaks containing at least one TTTA motif. The number of motifs within 500-bp windows around HOXC10 and HOXC13 peaks differed markedly. Most HOXC10-bound windows contained one or two TTTA motifs, whereas HOXC13-bound windows were shifted toward multiple motif instances (Fig. 3A,B). Throughout the genome and irrespective of HOX binding, clusters of multiple TTTA motifs are more common in inaccessible than in accessible NMP chromatin (Fig. 3C), suggesting two possible explanations for their enrichment at HOXC13 sites. On the one hand, HOXC13 could selectively bind to motif clusters, leading to an apparent preference for inaccessible chromatin since that is where most motif clusters are located. On the other hand, motif clusters could appear enriched simply because HOXC13 independently prefers inaccessible chromatin. To distinguish between these possibilities, we stratified HOXC10- and HOXC13-bound sites by pre-existing accessibility and compared their motif-count distribution to those of randomly sampled genomic regions of matching accessibility. HOXC13-bound regions contained more motifs than the corresponding background in both chromatin states, whereas HOXC10 showed the opposite pattern (Fig. 3D-G). Thus, enrichment for motif clusters at HOXC13 sites is not solely a consequence of their location in inaccessible chromatin.

**Figure 3:**
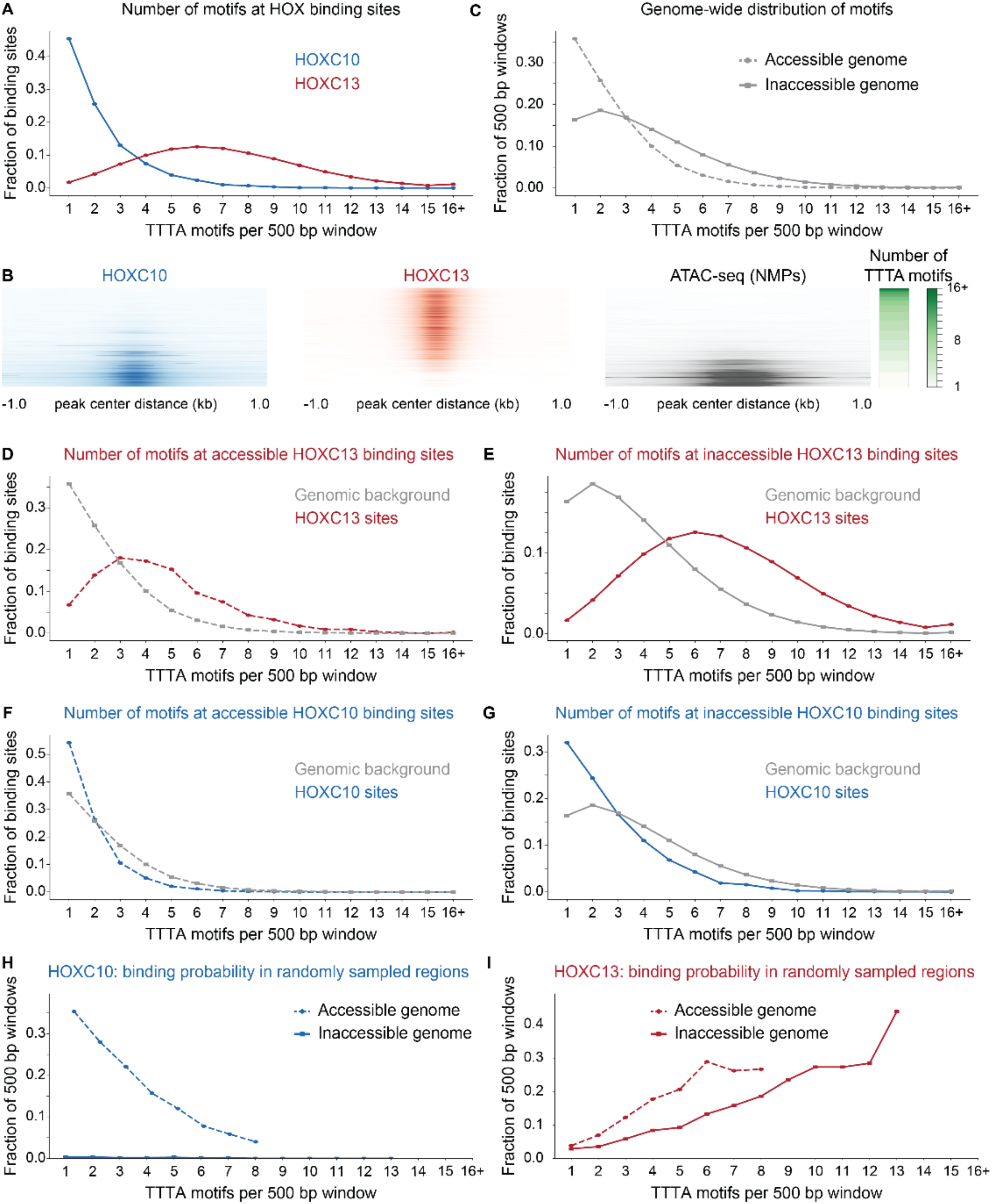
Motif multiplicity and baseline accessibility at HOX binding sites. (A) Distribution of TTTA motif counts in 500-bp windows at HOXC10 (blue; n = 9,032 sites) and HOXC13 (red; n = 209,801 sites) binding sites. Counts of 16 or more are grouped as 16+. (B) Aligned heatmaps showing HOXC10 and HOXC13 ChIP-seq signal, NMP ATAC-seq signal and TTTA motif counts at peak-centered regions sorted by motif count (n = 28,609). ChIP-seq and ATAC-seq windows span ±1 kb. (C) TTTA motif-count distributions in accessible (dashed, n=48,214) and inaccessible (solid; n = 4,780,619) genomic windows. (D,E) Motif-count distributions at accessible (D; n = 1,859) and inaccessible (E; n = 207,942) HOXC13 binding sites compared with the corresponding genomic backgrounds (gray; accessible, n = 48,214; inaccessible, n = 4,780,619). (F,G) Equivalent comparisons for accessible (F; n = 5,430) and inaccessible (G; n = 3,602) HOXC10 binding sites, using the same genomic backgrounds as in (D,E). (H,I) Fraction of 500-bp random genomic windows bound by HOXC10 (H) or HOXC13 (I), stratified by TTTA motif count and baseline accessibility. Dashed and solid lines indicate accessible (n = 17,771) and inaccessible (n = 28,388) windows, respectively, in each panel. In (A–I), n denotes the number of sites or windows containing at least one TTTA motif; in (H,I), bins with fewer than 50 eligible windows are omitted.

We next sampled random 500-bp genomic windows stratified by pre-existing chromatin accessibility, counted their TTTA motifs, and measured how often windows in each motif-count class were bound by either factor. HOXC10 binding was restricted to accessible chromatin and was most frequent at sites with one to three motifs; its binding probability decreased as motif number increased (Fig. 3H). In contrast, the probability of HOXC13 binding increased with motif number (Fig. 3I). At a given motif count, accessible windows were more likely to be bound by HOXC13 than inaccessible windows, arguing against an intrinsic preference of HOXC13 for inaccessible chromatin itself.

If preferential binding to motif clusters rather than inaccessible chromatin is a major determinant of HOXC13 binding, altering the chromatin landscape in a way that shifts motif clusters to accessible chromatin should not lead to loss of HOXC13 binding and thus result in a higher overlap between HOXC13 binding and accessible chromatin. We tested this prediction using rostral MNs (Fig. 4A)^10^; in this cell type, accessible chromatin contains more TTTA motif clusters in comparison to the NMP differentiation model (Fig. 4B and Fig. S4A). Consistent with HOXC13 preferring motif clusters over inaccessible chromatin, a substantially larger fraction of HOXC13 peaks mapped to accessible chromatin in rostral MNs as compared to the NMP differentiation (Fig. 4C). In both NMP-derived and rostral MNs, HOXC13 preferred regions with high motif counts, whereas HOXC10 occupied regions with fewer motifs (Fig. 4D, and S4B,C), arguing that HOXC13 binding to motif clusters is not dependent on the cellular context. In NMP-derived MNs, the vast majority of regions bound by HOXC13 are in inaccessible chromatin. In rostral MNs, some of these regions are accessible, whereas others are inaccessible in both cell types (Fig. 4E). If HOXC13 favored inaccessible chromatin, sites that are inaccessible and bound by HOXC13 in NMPs but are accessible in rostral MNs should not be bound in rostral MNs. However, for both HOXC10 and HOXC13, a higher fraction of NMP-peaks was bound by the respective factor in rostral MNs at sites that are accessible in rostral MNs as compared to sites that are inaccessible (Fig. 4E)

**Figure 4:**
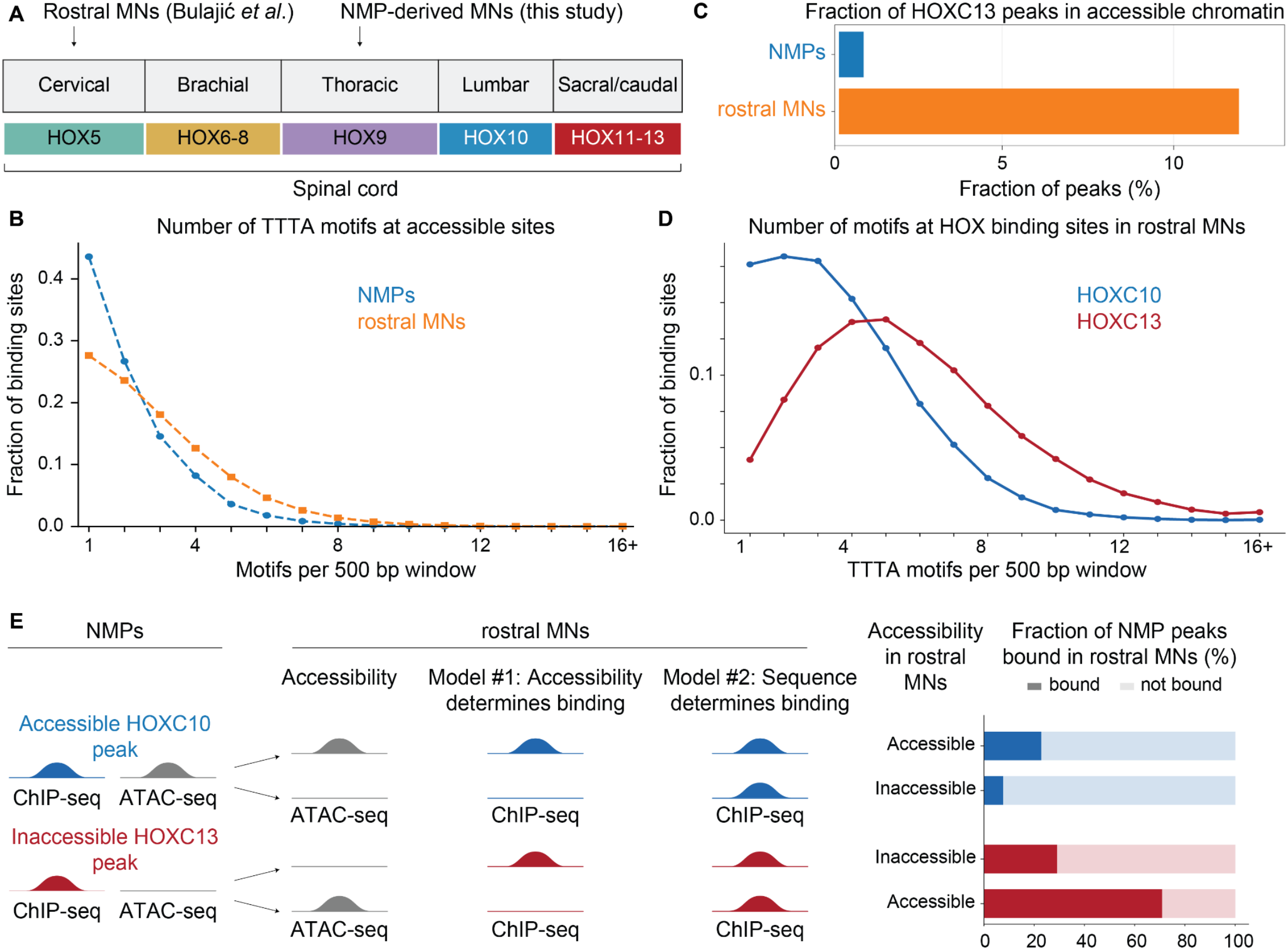
Differing chromatin confirms HOXC13 preference to multiple motifs. (A) Schematic of rostrocaudal *Hox* expression domains and the relative positional identities of the rostral MN differentiation context from Bulajić et al. (2020) and the more posterior, thoracic NMP-derived population used in this study. (B) TTTA motif-count distributions in 500-bp windows at accessible sites in NMPs (blue; 18,446 sites) and rostral MNs (orange; 68,663 sites). (C) Percentage of HOXC13 peaks located in accessible chromatin in each context. (D) TTTA motif-count distributions in 500-bp windows at HOXC10 (blue; n = 10,186) and HOXC13 (red; n = 90,965) binding sites in rostral MNs. In (B,D), n denotes the number of windows containing at least one TTTA motif. (E) Schematic illustrating accessibility-driven and sequence-driven models of HOX binding across chromatin contexts. Bars show the percentages of HOXC10 peaks accessible in NMPs (upper) and HOXC13 peaks inaccessible in NMPs (lower) bound by the respective factor in rostral MNs, stratified by accessibility in rostral MNs.

**Figure S4:**
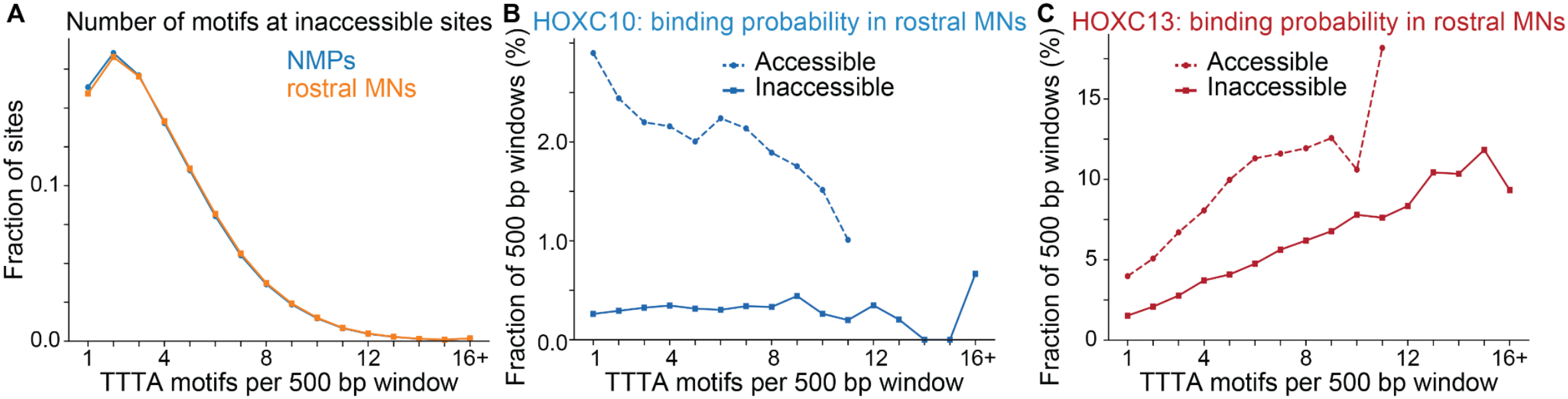
Motif multiplicity and HOX binding in the rostral motor neuron context. (A) TTTA motif-count distributions at inaccessible sites in NMPs (blue; n = 177,749) and rostral MNs (orange; n = 177,749), using 500-bp windows. (B,C) Percentage of 500-bp genomic windows bound by HOXC10 (B) or HOXC13 (C) in the rostral MN context, stratified by TTTA motif count and accessibility. Dashed and solid curves denote accessible (n = 103,528) and inaccessible (n = 177,749) windows, respectively. Counts of 16 or more are pooled.

Thus, while HOXC10 binding is strongly constrained by chromatin accessibility, HOXC13 binding is less affected by changing the cellular accessibility landscape. The apparent preference of HOXC13 for inaccessible chromatin in NMP-derived MNs therefore emerges from its capacity to bind motif-dense regions in either chromatin state and a preferential enrichment of motif clusters in inaccessible chromatin. These results support a model in which HOXC13 target selection is strongly shaped by motif-cluster distribution, whereas HOXC10 lacks the ability to engage inaccessible chromatin and preferentially occupies accessible regions containing fewer motifs.

### The homeodomain is the most important domain for determining the genome-wide binding pattern of HOXC10 and HOXC13

HOXC10 and HOXC13 contain an intrinsically disordered N-terminus, a DNA-binding homeodomain (HD), and a short C-terminus (Fig. 5A). Based on their differential preference for clusters of TTTA motifs, we speculated that the HD - responsible for reading out the TTTA motif - is the primary determinant of differences in HOXC10 versus HOXC13 binding. To test this hypothesis, we generated cell lines inducibly expressing all eight combinations of these HOXC10- and HOXC13-derived regions. Constructs are named by the origin of each segment; for example, HOXC10-13-10 contains the HOXC10 N-terminus, HOXC13 HD, and HOXC10 C-terminus. Using the NMP differentiation and 24-h induction scheme established above (Fig. 1A), we mapped genome-wide binding of these chimeras by ChIP-seq. Importantly, induction of chimera expression did not activate expression of endogenous *Hoxc10* or *Hoxc13* (Fig. S5A).

**Figure 5:**
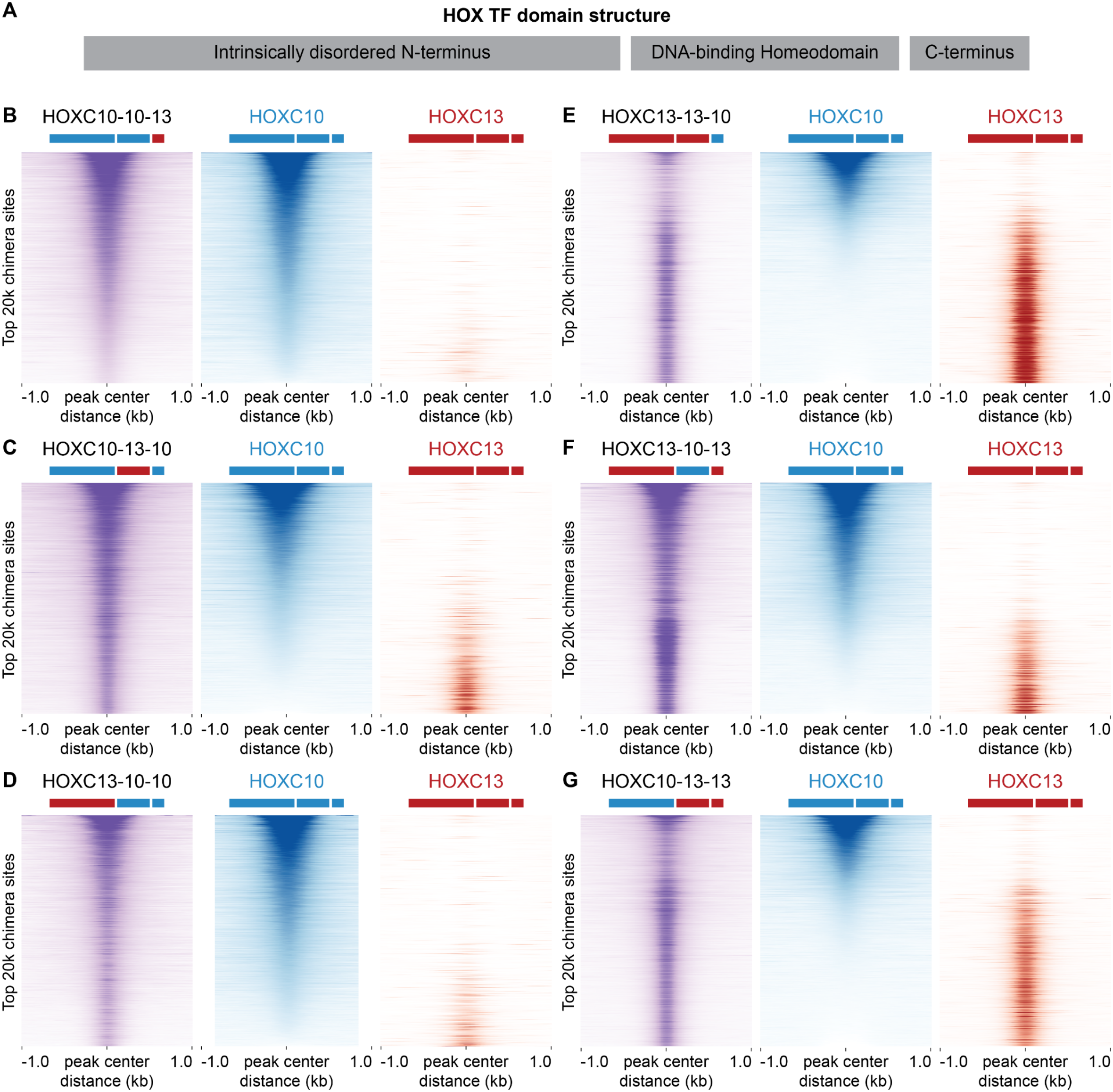
Domain swaps chimeras binding patterns. (A) Schematic of the N-terminal region, DNA-binding homeodomain and C-terminal region of HOX transcription factors. Chimera names list the source of these three regions in that order; 10 and 13 denote HOXC10 and HOXC13, respectively. (B–G) ChIP-seq heatmaps comparing each chimera with HOXC10 and HOXC13 at up to 20,000 top-ranked chimera binding sites: 10-10-13 (B; n = 20,000), 10-13-10 (C; n = 20,000), 13-10-10 (D; n = 18,261), 13-13-10 (E; n = 18,529), 13-10-13 (F; n = 20,000) and 10-13-13 (G; n = 20,000). Rows represent peak-centered regions spanning ±1 kb; n denotes the number of regions included in each heatmap. Chimera, HOXC10 and HOXC13 signals are shown in purple, blue and red, respectively. Domain schematics above the heatmaps identify the parental origin of each region. All heatmaps in (B-G) are sorted by HOXC10 ChIP-seq signal.

**Figure S5:**
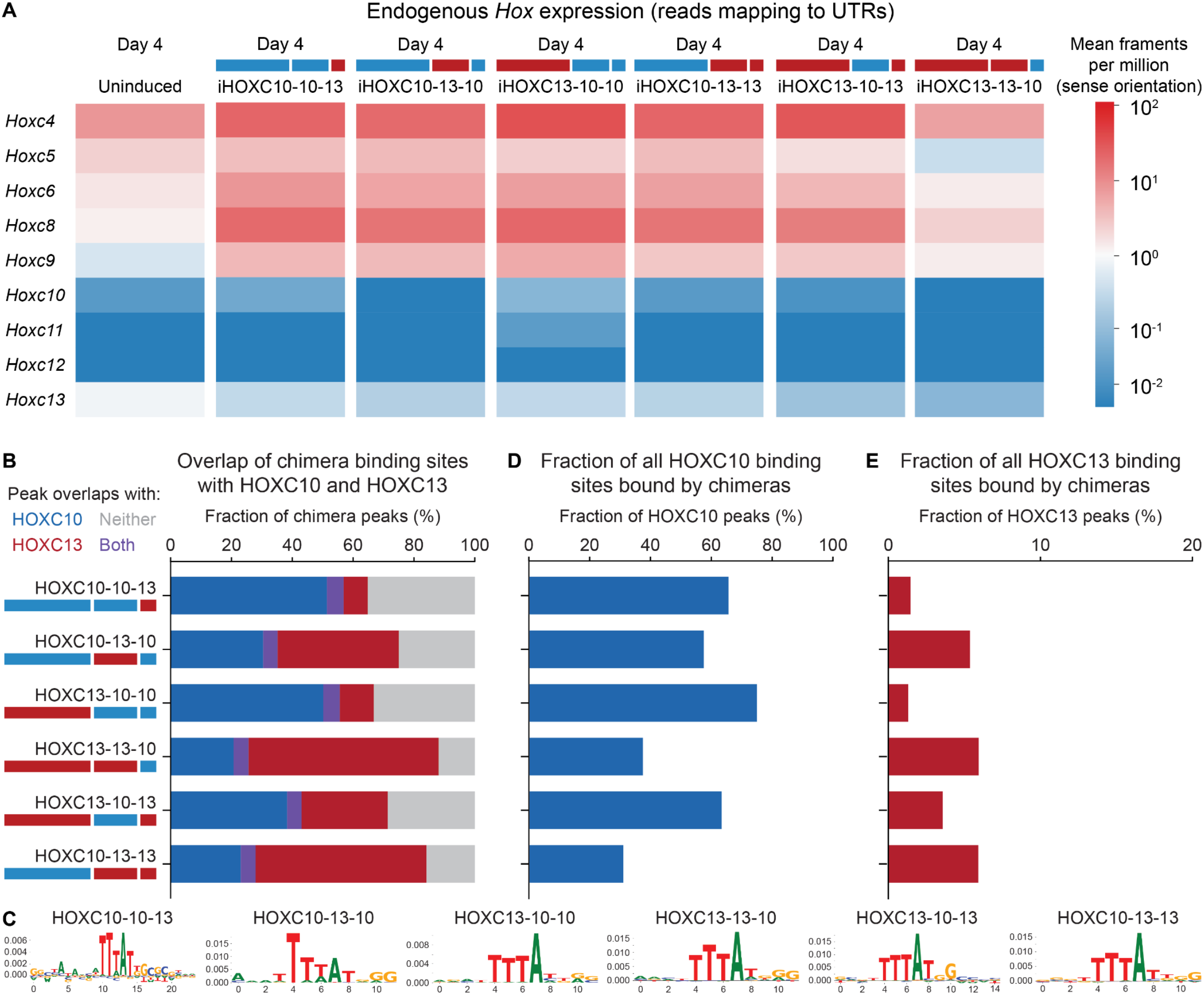
Overlap and sequence motifs of chimera binding sites. (A) Expression levels of endogenous *Hoxc* genes as measured by quantifying RNA-seq reads mapping to the untranslated regions (UTRs) that are not present on the chimeric transgenes. UTR reads are detected for *Hoxc* genes up to *Hoxc9*, but not for *Hoxc10*-*Hoxc13*, indicating that the induction of the chimeric transgenes does not affect endogenous *Hoxc10* or *Hoxc13* expression.(B) Percentage of each chimera peak set overlapping HOXC10 only (blue), HOXC13 only (red), both parental factors (purple) or neither (gray). Domain schematics indicate the parental origin of each region. (C) Sequence logos associated with binding sites of each of the six indicated chimeras. (D,E) Percentage of all HOXC10 peaks (D) or all HOXC13 peaks (E) overlapped by each chimera.

While domain exchange might theoretically generate new binding specificities, the majority of peaks for each chimera overlapped either HOXC10 or HOXC13 sites, and all chimeras exhibited motifs similar to the wild-type proteins (Fig. 5B-G, Fig. S5B,C). At the same time, no chimera fully reproduced either HOXC10 or HOXC13 wild-type binding pattern (Fig. S5D,E). This allowed us to use the chimeras to determine how each domain shifts binding between the two wild-type patterns. Among the three chimeras containing only one HOXC13-derived domain, HOXC10-13-10, which contains the HOXC13 HD, showed the greatest overlap with HOXC13 sites; the other two primarily recapitulated HOXC10 binding (Fig. 5B-D, S5B,D,E). Conversely, HOXC13-10-13, which contains the HOXC10 HD, shared many sites with HOXC10, whereas chimeras containing the HOXC13 HD were more similar to HOXC13 (Fig. 5E-G,S5B,D,E).

Because HOXC13 binding in NMP-derived MNs occurs predominantly in inaccessible chromatin, chimeras that more closely recapitulate the HOXC13 pattern should also occupy less accessible regions. Consistent with this expectation, HOXC13-10-10 and HOXC10-10-13 primarily occupied sites in accessible chromatin with high pre-induction ATAC-seq signal, whereas HOXC10-13-10 occupied both regions with high and low ATAC-seq signal (Fig. 6A and Fig. S6A-C). Replacing any HOXC13 domain with its HOXC10 counterpart shifted binding toward more accessible chromatin, with the HD swap producing the largest effect (Fig. 6A and Fig. S6D-F). A linear model partitioning the contribution of the three domains to variation in pre-induction accessibility likewise identified the HD as the strongest determinant for binding to inaccessible chromatin, while detecting smaller contributions from the N- and C-termini (Fig. 6B).

**Figure 6:**
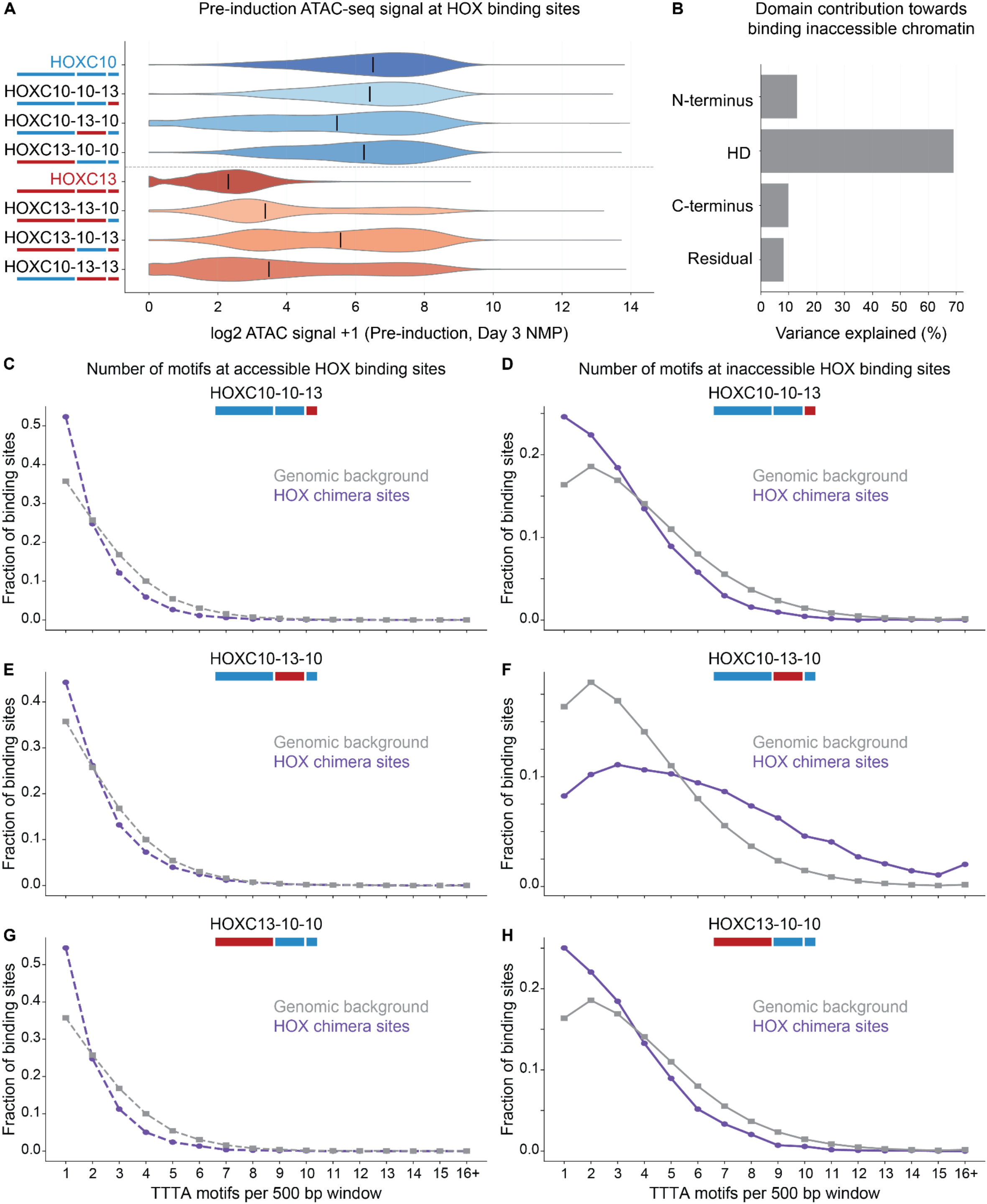
Baseline accessibility and motif multiplicity at chimera binding sites. (A) Violin plots of day 3 NMP pre-induction ATAC-seq signal at up to 20,000 top-ranked binding sites of HOXC10 (n = 15,370), 10-10-13 (n = 20,000), 10-13-10 (n = 20,000), 13-10-10 (n = 18,261), HOXC13 (n = 20,000), 13-13-10 (n = 18,529), 13-10-13 (n = 20,000) and 10-13-13 (n = 20,000). The horizontal axis shows log2(ATAC signal + 1). Blue and warm hues distinguish the two parental groups and their associated chimeras; black ticks mark the displayed mean values. (B) Percentage of variance assigned to the N-terminal region, homeodomain (HD), C-terminal region and residual component in the domain-contribution analysis of median accessibility across the eight constructs (n = 8 constructs). (C–H) TTTA motif-count distributions in 500-bp windows at accessible and inaccessible binding sites of 10-10-13 (C, n = 6,962; D, n = 5,477), 10-13-10 (E, n = 6,653; F, n = 14,427) and 13-10-10 (G, n = 5,848; H, n = 5,432). Purple curves show chimera sites; gray curves show the corresponding genomic backgrounds (accessible, n = 48,214; inaccessible, n = 4,780,619). Accessible-site comparisons use dashed lines and inaccessible-site comparisons use solid lines. Counts of 16 or more are pooled. In (C–H), n denotes the number of windows containing at least one TTTA motif.

**Figure S6:**
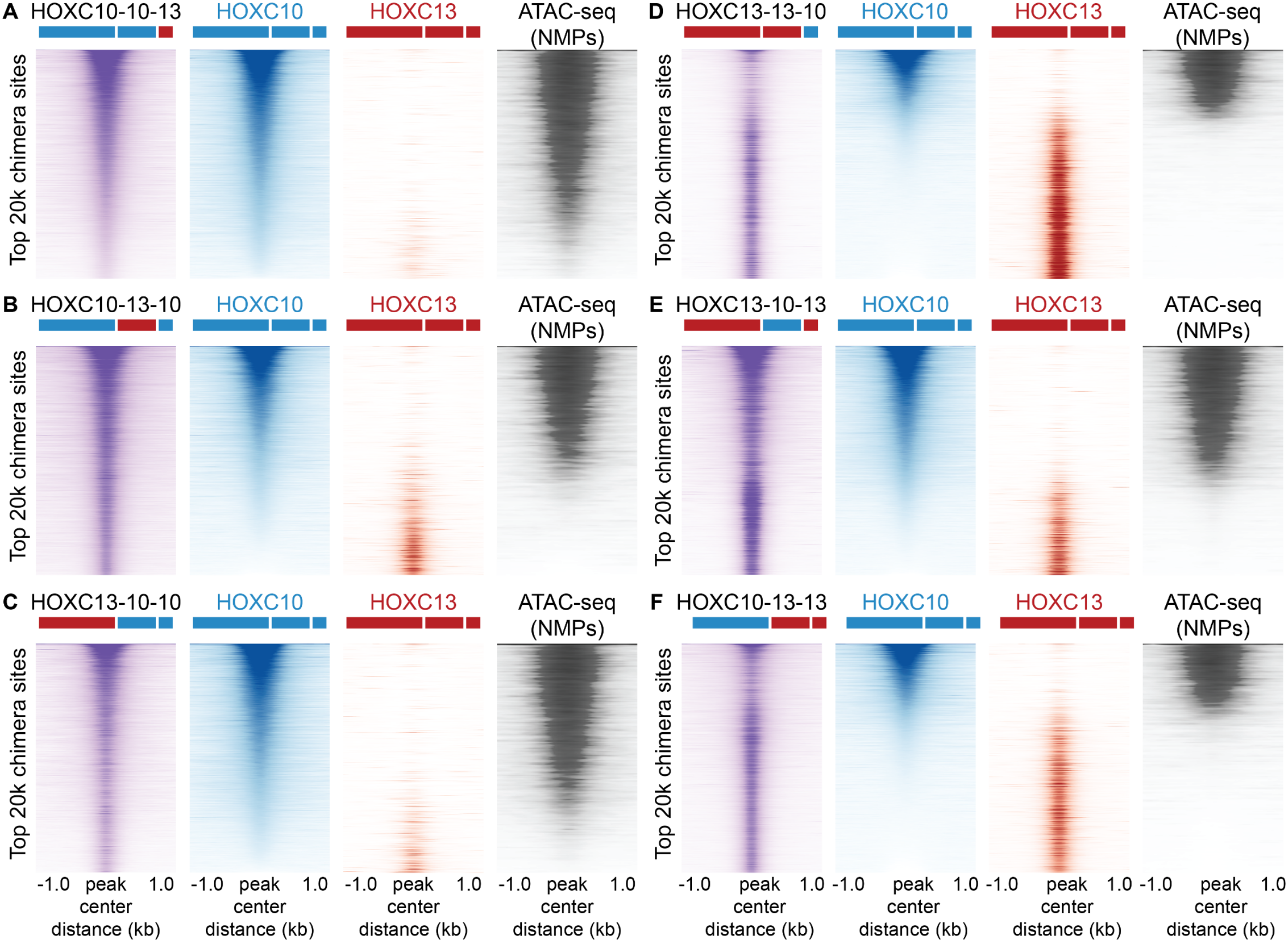
Baseline accessibility at chimera binding sites. (A–F) Aligned heatmaps of chimera ChIP-seq, HOXC10 ChIP-seq, HOXC13 ChIP-seq and NMP ATAC-seq at up to 20,000 top-ranked binding sites of 10-10-13 (A; n = 20,000), 10-13-10 (B; n = 20,000), 13-10-10 (C; n = 18,261), 13-13-10 (D; n = 18,529), 13-10-13 (E; n = 20,000) and 10-13-13 (F; n = 20,000). Each row represents a peak-centered region spanning ±1 kb; n denotes the number of regions included in each heatmap. Chimera, HOXC10 and HOXC13 signals are shown in purple, blue and red; baseline ATAC-seq signal is grayscale. Domain schematics indicate the parental origin of the N-terminal region, homeodomain and C-terminal region. All heatmaps in (A-F) are sorted by HOXC10 ChIP-seq signal.

We next tested whether the HD also controls the preference for TTTA motif clusters. Chimera-bound regions were stratified by accessibility and compared with motif-count distributions in random accessible and inaccessible regions. The single-domain chimeras HOXC10-10-13 and HOXC13-10-10 contained fewer motifs than the corresponding genomic background (Fig. 6C-H). By contrast, introducing the HOXC13 HD into HOXC10 shifted HOXC10-13-10 binding toward motif clusters in inaccessible chromatin (Fig. 6F), although it retained HOXC10-like binding to low-motif regions in accessible chromatin (Fig. 6E). Conversely, HOXC13-10-13 had a strongly reduced preference for motif clusters even in inaccessible chromatin, whereas chimeras containing the HOXC13 HD together with either the HOXC13 N- or C-terminus bound to sites with more motifs than the background distribution in inaccessible chromatin (Fig. S7A-F).

**Figure S7:**
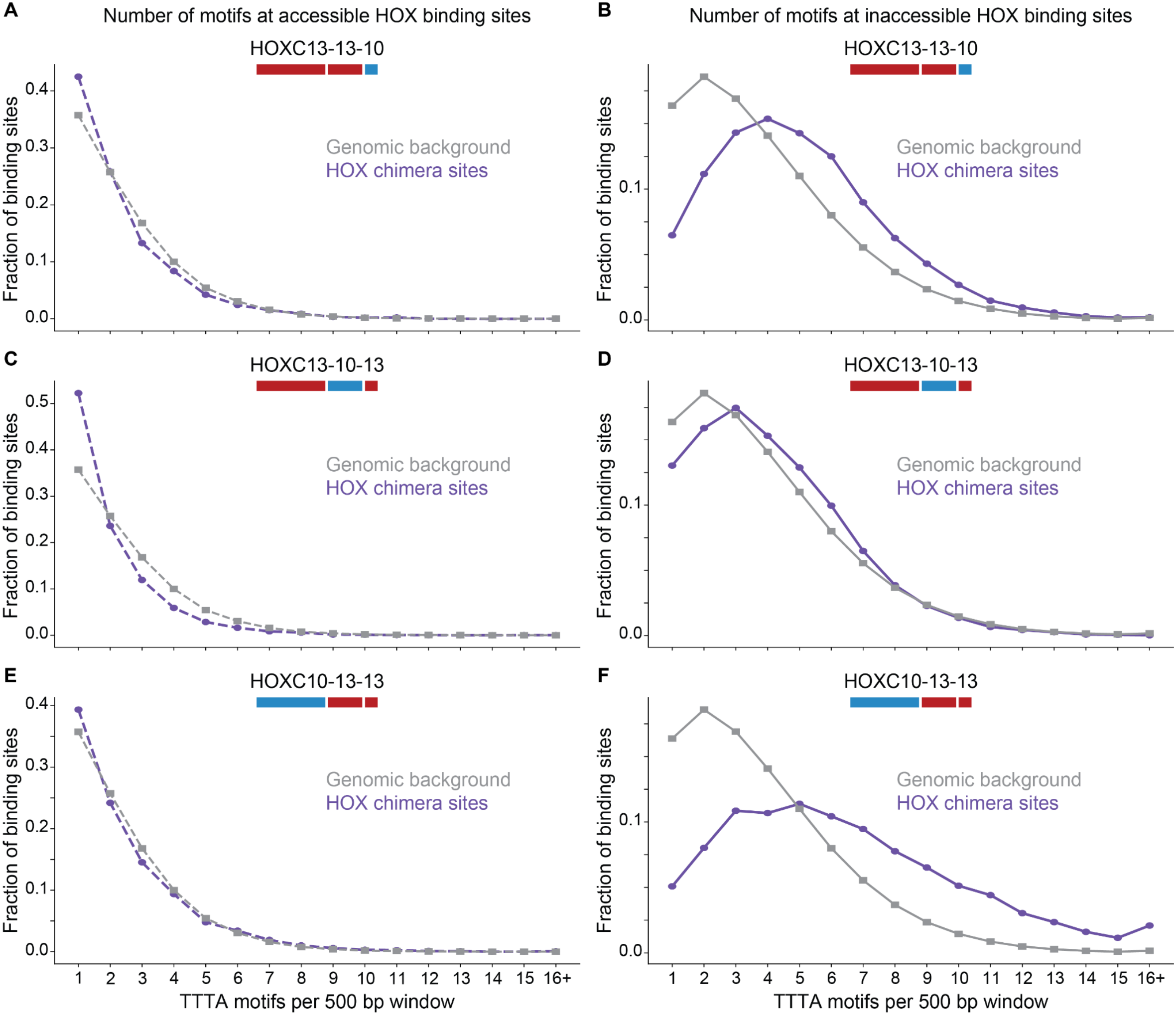
Motif Multiplicity at additional chimeral binding site. (A–F) Distributions of TTTA motif counts in 500-bp windows at accessible (A,C,E) and inaccessible (B,D,F) binding sites of 13-13-10 (A, n = 3,400; B, n = 13,271), 13-10-13 (C, n = 5,455; D, n = 11,308) and 10-13-13 (E, n = 4,129; F, n = 14,163), compared with the corresponding genomic backgrounds (gray; accessible, n = 48,214; inaccessible, n = 4,780,619). Purple curves represent the indicated chimera sites. n denotes the number of windows containing at least one TTTA motif.

Having established how individual HOX domains contribute towards the wild-type binding patterns, we asked whether our interpretation was supported by a convolutional neural network predicting WT and chimera binding. We trained a shared multi-task model jointly on the peaks bound by HOXC10, HOXC13, and the six domain-swap proteins introduced above. Attribution analysis recovered the same HOX-family motif for all six chimeras rather than new chimera-specific motif identities (Fig. S8A,B). The median number of Fi-NeMo-identified informative cognate motif instances per peak increased broadly with the number of HOXC13-derived domains (Fig. S8A,B). Strikingly, the model identified a median of only two HOX motifs predictive of binding for HOXC13-10-13 peaks, whereas for the other chimeras with at least two HOXC13 domains and the WT HOXC13 protein, it found medians of five to seven informative HOX motifs per peak (Fig. S8B).

**Figure S8:**
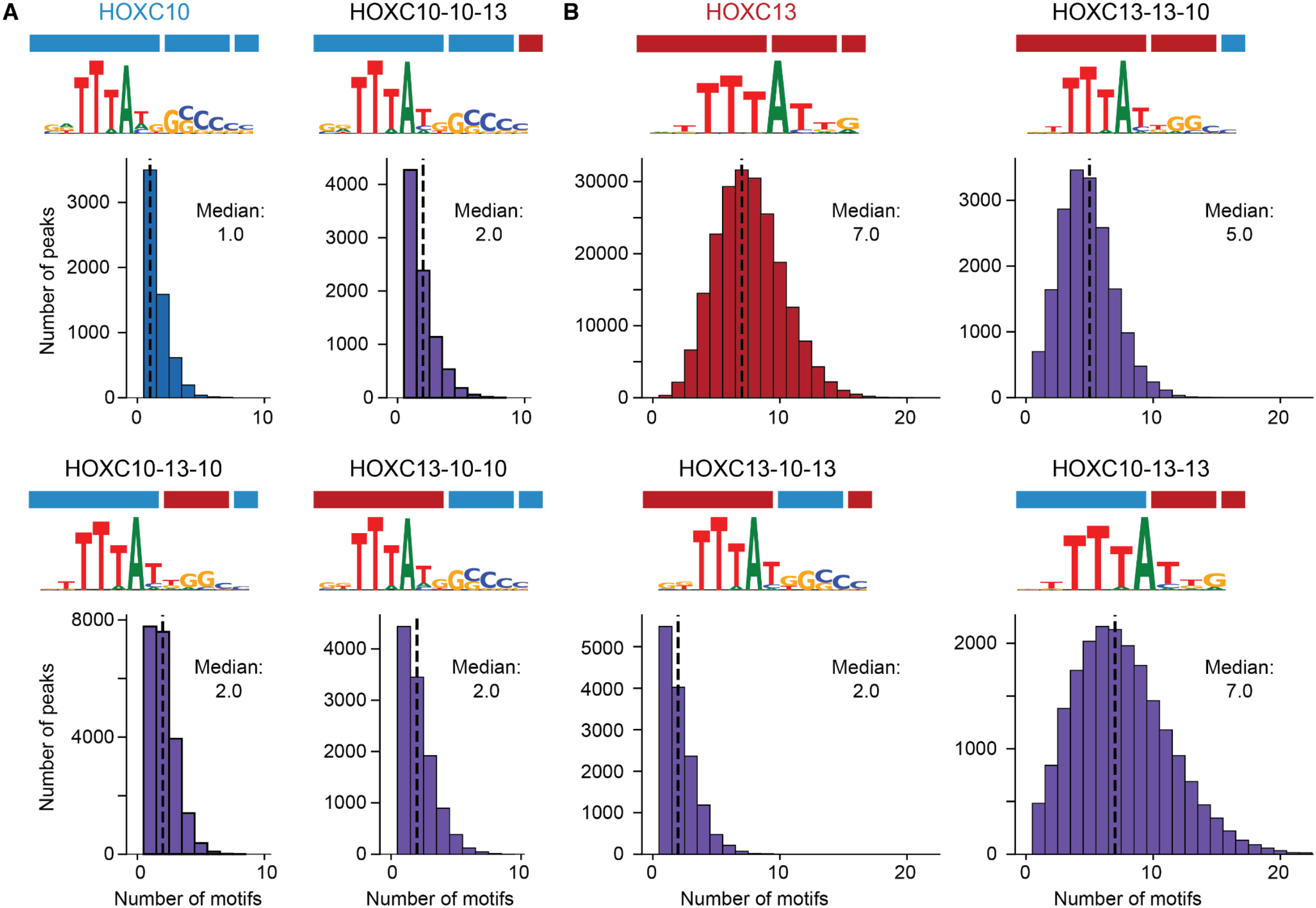
Convolutional neural network analysis HOX chimera binding sites. A-B) For each named chimera, each panel contains the top-ranked motif discovered by TF-MoDISco in differential DeepLIFT sequence attributions and the numbers of cognate HOX motif instances identified by Fi-NeMo in DeepLIFT attributions at the relevant wild-type or chimera protein’s binding sites.

Together, motif-cluster preference, binding to inaccessible chromatin, and similarity to the wild-type binding patterns are closely coupled. While all three domains contribute to HOX genomic binding, the HD has the largest effect on genome-wide target selection and is both required and sufficient to confer preferential binding to motif clusters in inaccessible chromatin in the chimeric context.

### The homeodomain controls the frequency rather than the duration of chromatin binding

Together, imaging and genomics measurements suggest that the greater fraction of long-lived HOXC13 interactions might enable binding to motif clusters in inaccessible chromatin. For instance, a high percentage of long-lasting events could allow multiple HOXC13 molecules to simultaneously occupy the same motif cluster, stabilize each other’s binding and provide a strong barrier against encroaching nucleosomes.

The chimeras provide a direct test for this hypothesis: if long-lived interactions are required for such binding to motif clusters in inaccessible chromatin, HOXC10-13-10 should show more long-lived events than HOXC10, whereas replacing the HD from HOXC13 with that of HOXC10 should reduce them. Contrary to this prediction, the HOXC10-13-10 construct did not have an increased fraction of long-lived trajectories as compared to HOXC10 (Fig. 7A), whereas HOXC13-10-13 had a detectable but minor reduction as compared to HOXC13. The HD nevertheless altered the overall bound fraction: HOXC10-13-10 had more chromatin-bound molecules than HOXC10 (Fig. 7B). Likewise, HOXC13-10-13 had a lower fraction of chromatin-bound molecules than HOXC13, even though this difference did not pass our threshold for statistical significance (p_adj_=0.12). FRAP experiments supported this result: constructs containing the HOXC10 HD showed greater initial recovery, consistent with a larger diffusing population, but the subsequent recovery kinetics over the first minute were similar within each pair (Fig. S9A,B). Thus, the HOXC13 HD increases the probability that molecules are chromatin-associated without measurably increasing the fraction of long-lived events.

**Figure 7:**
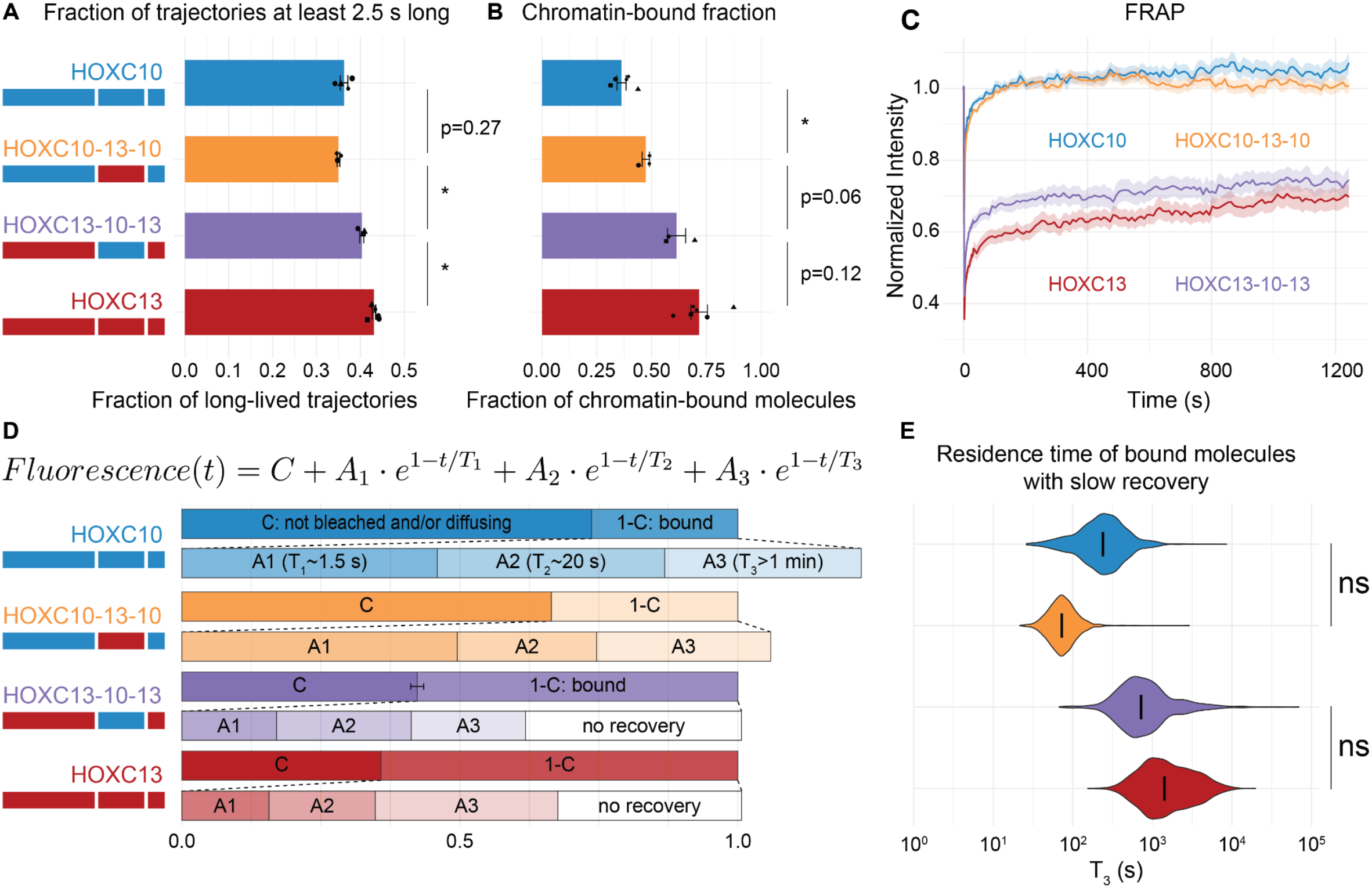
The HOXC13 HD increases the frequency of chromatin binding. (A) Quantification of the percentage of chromatin-bound molecules in mESCs. Bars show the average value across replicates (n=6 for HOXC10 and HOXC13, n=3 for HOXC10-13-10 and HOXC13-10-13) +/- 1 Standard Error of the Mean (SEM). Two-sided Welch’s t-tests were performed to evaluate statistical significance, and corrected for multiple testing with the Holm-Bonferroni method. Stars indicate adjusted p-values under 0.05. (B) Quantification of the percentage of trajectories that are at least 2.5 s long measured by slow SMT in widefield configuration in mESCs. Bars show the average value across replicates (n=6 for HOXC13, n=4 for HOXC10 and n=3 for HOXC10-13-10 and HOXC13-10-13) +/- 1 Standard Error of the Mean (SEM). Two-sided Welch’s t-tests were performed to evaluate statistical significance, and corrected for multiple testing with the Holm-Bonferroni method. Stars indicate adjusted p-values under 0.05. In (A,B), n denotes the number of independent biological replicates. Within each replicate, all trajectories from all nuclei were pooled and analyzed together. (C-E) FRAP characterizing the slow recovery of a bleached area in mESCs. (C) shows the average recovery curve normalized to the pre-bleach intensity and corrected for photo-bleaching during image acquisition, averaged across all nuclei from all replicates of the experiment (n=44 for HOXC10, n=48 for HOXC13, n=65 for HOXC10-13-10 and n=40 for HOXC13-10-13). The ribbon depicts the average value +/- 1 SEM. (D,E) show the results of modeling the recovery curves with a tri-exponential. In (D), A1, A2, A3 and the fraction of molecules not described by the bi-exponential fit were normalized to 1-C, so that we can report relative fractions of bound molecules with quick (A1), intermediate (A2), slow (A3) and no recovery. For all parameters, median values of 1,000 bootstrap iterations are shown. In (E), violin plots show the spread of the T_3_ parameter derived from 1,000 bootstrap iterations. The bold horizontal line depicts the median value of all iterations. The distribution of bootstrap parameters was used for statistical testing (see Methods), and p-values were corrected with the Holm-Bonferroni method. Stars indicate adjusted p-values lower than 0.05. See Fig. S9 for statistical testing and additional plots.

**Figure S9:**
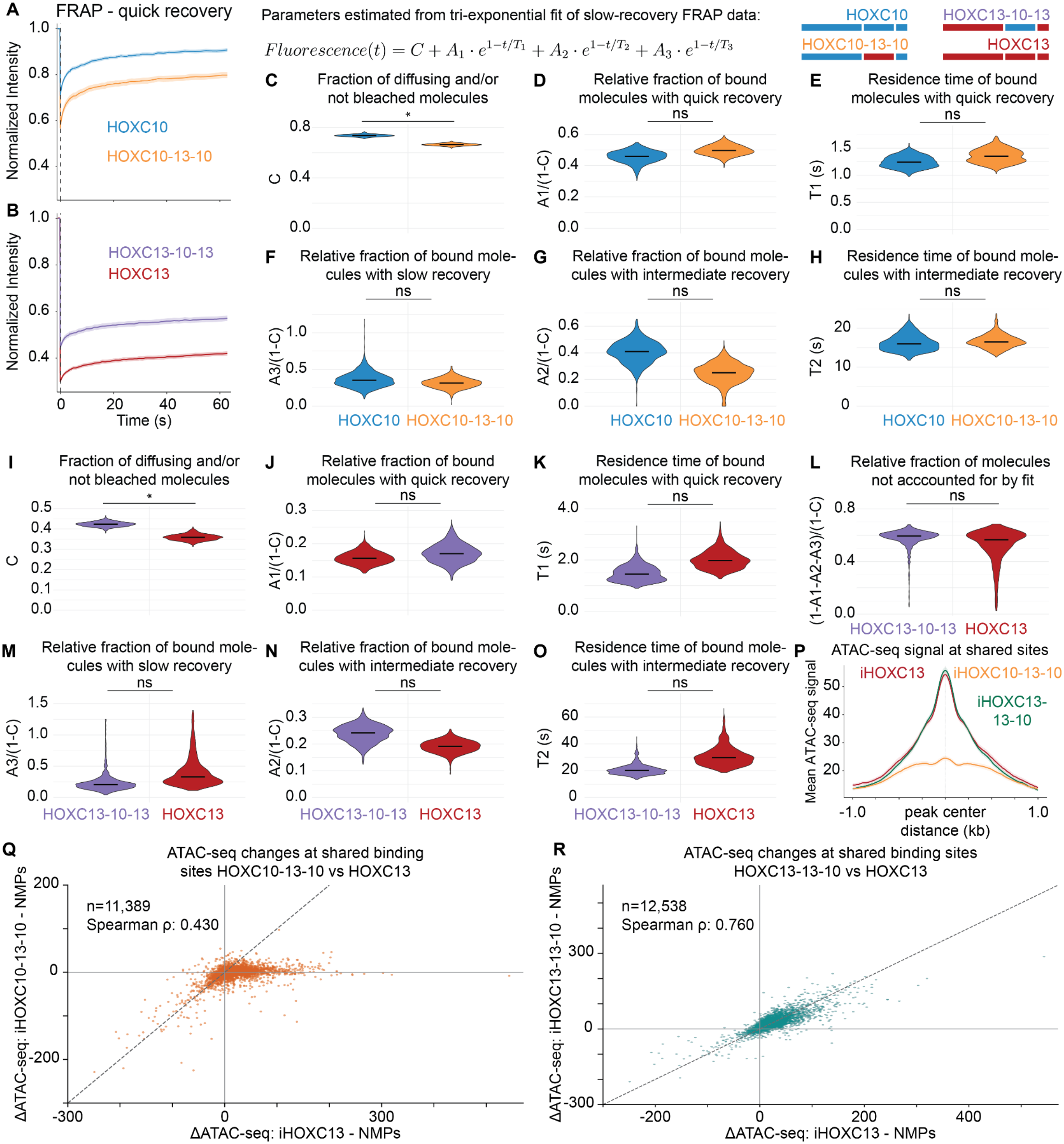
The HOXC13 HD increases the frequency of chromatin binding, but is not sufficient to recapitulate chromatin remodeling and transcriptional signature induced by HOXC13. (A-B) Average FRAP curve characterizing the quick recovery in live mESCs expressing Halo-HOXC10 and Halo-HOXC10-13-10 (A) or Halo-HOXC13 and Halo-HOXC13-10-13 (B). Intensities are normalized to the pre-bleach intensity, corrected for photo-bleaching during image acquisition and averaged across all nuclei from all replicates of the experiment (n=90). The ribbon depicts the average value +/- 1 SEM. (C-O) Results of bootstrapping analysis of the tri-exponential fit modeling the slow FRAP recovery curves in Fig. 7C. Violin plots show the spread of parameters derived from 1,000 bootstrap iterations. The bold horizontal line depicts the median value of all iterations. The distribution of bootstrap parameters was used for statistical testing (see Methods), and p-values were corrected with the Holm-Bonferroni method. Stars indicate adjusted p-values lower than 0.05. (Q,R) Scatterplots between induced-minus-baseline ATAC-seq changes at shared sites for HOXC13 versus 10-13-10 (Q) or 13-13-10 (R), with Spearman correlations shown.

Because the SMT and short FRAP measurements could not resolve the longest-lived interactions, we extended FRAP imaging to 20 min and modeled the FRAP recovery with a tri-exponential fit (see Methods). HOXC10 and HOXC10-13-10 followed similar kinetics and only differed in the fraction of diffusing molecules (Fig. 7C-E, and S9C-H). Likewise, HOXC13 and HOXC13-10-13 recovery kinetics were very similar to each other, and only the fraction of diffusing molecules was significantly different (Fig. 7C-E, S9I-O). In agreement with the SMT data, the fraction of fluorescence that recovers rapidly within 1-2 s was not affected by either HD swap (Fig. S9D,J). This suggests that the difference in the fraction of short- vs long-lived binding events between WT HOXC10 and HOXC13 is controlled by domains other than the HD. Unlike HOXC10 and HOXC10-13-10, neither HOXC13 nor HOXC13-10-13 recovered fully within 20 min (Fig. 7C,D), revealing exceptionally stable interactions in the range of hundreds of seconds (Fig. 7E). We did not detect a difference in the duration of the longest-lived events between either HD swap (Fig. 7E).

Taken together, the HD does not impact the percentage of long-lived binding events, ruling out that a high fraction of long-lived interactions is required for binding to motif clusters in inaccessible chromatin. However, exchanging the HD does affect the bound fraction without having an effect on long-term FRAP recovery kinetics. Together, these results imply that the HD controls the frequency at which individual molecules bind to chromatin, rather than the duration of binding.

### The HOXC13 homeodomain and N-terminus are jointly required for HOXC13-like transcriptional output

Pioneering activity entails binding to inaccessible chromatin and recruiting chromatin remodelers to increase accessibility locally^40^; it has been proposed that long residence times contribute to support this activity^19^. While the HOXC13 HD is sufficient for binding to sites with clusters of motifs in inaccessible chromatin, it does not alone recapitulate the high fraction of long-lived binding events that we observe for WT HOXC13. We thus hypothesized that the HOXC13 HD might not be sufficient to remodel chromatin and elicit the same transcriptional changes as the WT HOXC13 protein.

While a subset (21.17%, ΔATAC-seq>10 RPKM) of initially inaccessible HOXC13-bound regions gained accessibility after HOXC13 induction, HOXC10 binding reduced the ATAC-seq signal at its binding sites, even though these sites did remain accessible (Fig 8A,B). HOXC10-13-10 binding to inaccessible chromatin was not sufficient to elicit changes in accessibility (Fig. 8C, and S9P), even at sites where HOXC13 does increase accessibility when bound (Fig. S9Q). Similarly to HOXC10, accessibility was reduced upon HOXC10-13-10 binding at sites that were initially accessible (Fig. 8C). The N-termini of HOXC10 and HOXC13 are predicted to be intrinsically disordered, and transcription-factor intrinsically disordered regions can mediate cofactor recruitment^41^. In agreement with this hypothesis, combining the HOXC13 N-terminus and HD did lead to increased accessibility at its binding sites in inaccessible chromatin (Fig. 8C). However, at accessible sites, HOXC13-13-10 behaved similarly to HOXC10 and reduced accessibility. At regions bound by both HOXC13 and HOXC13-13-10, the accessibility changes induced by the two proteins were strongly correlated (Spearman rho = 0.760; Fig. S8R).

**Figure 8:**
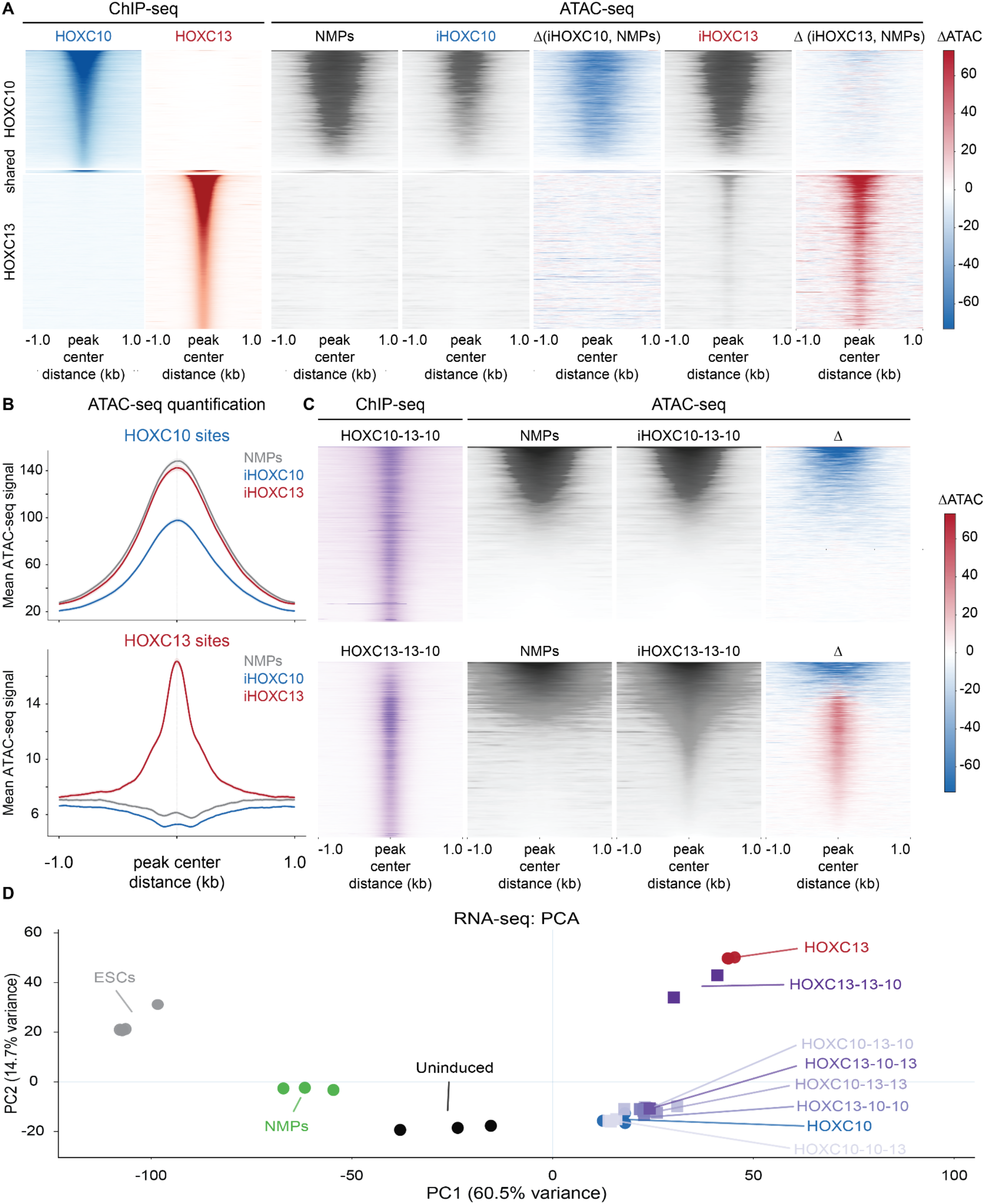
The HOXC13 N-terminus is required to recapitulate the the chromatin remodeling and transcriptional signature induced by HOXC13. (A) Aligned HOXC10 and HOXC13 ChIP-seq heatmaps and ATAC-seq heatmaps at HOXC10-unique (n = 15,007), shared (n = 364) and HOXC13-unique (n = 19,637) sites. ATAC-seq panels show the uninduced pre-induction baseline (labeled NMPs), signal after HOXC10 or HOXC13 induction, and the corresponding induced-minus-baseline displays. Grayscale indicates ATAC-seq signal; blue and red in the change displays indicate decreases and increases, respectively. Regions span ±1 kb around peak centers. Heatmaps are sorted by HOXC10 (top “HOXC10” and middle “shared” panel) or HOXC13 (bottom “HOXC13” signal) ChIP-seq signal. (B) Mean ATAC-seq profiles at unique HOXC10 sites (upper, n = 15,007) and unique HOXC13 sites (lower, n = 19,637), comparing the uninduced baseline (gray), HOXC10 induction (blue) and HOXC13 induction (red). (C) ChIP-seq and ATAC-seq heatmaps at 10-13-10 (upper; n = 19,960) and 13-13-10 (lower; n = 18,529) binding sites. ATAC-seq panels show baseline, induced signal and induced-minus-baseline changes over ±1 kb around peak centers. In (A,B), n denotes the number of genomic regions in each heatmap. Heatmaps are sorted by NMP ATAC-seq signal. (D) Principal component analysis (PCA) of RNA-seq samples from ESCs, day 3 NMPs, stage-matched uninduced day 4 cells and day 4 cells induced with HOXC10, HOXC13 or the indicated chimeras. PC1 and PC2 explain 60.5% and 14.7% of the variance, respectively.

Since the HOXC13 HD is not sufficient for chromatin remodeling, we speculated that it is also not sufficient to induce the same transcriptional changes as WT HOXC13. To test this hypothesis, we performed RNA-seq on uninduced ESCs, NMPs, and day-4 NMP-derived MNs induced for 24 h to express HOXC10, HOXC13, or each chimera. Principal component analysis separated the developmental stages, and all induced samples were separated from uninduced motor neuron progenitors (Fig. 8D). HOXC10- and HOXC13-expressing cells also separated from one another, and the majority of chimeras clustered with HOXC10. Notably, HOXC10-13-13 showed a substantially HOXC13-like binding profile (Fig. 5G) but a HOXC10-like transcriptional state, demonstrating that similarity in genome-wide occupancy is not sufficient for HOXC13-like regulation. Only HOXC13-13-10 which contains both the HOXC13 N-terminus and HD, clustered together with WT HOXC13 (Fig. 8D). Together, these results indicate that multiple protein domains contribute distinct but interdependent functions to posterior HOX diversification. The HOXC13 HD directs binding to motif-dense regions, including regions in inaccessible chromatin, whereas the HOXC13 N-terminus is required for efficient remodeling at those sites and, together with the HD, for HOXC13-like transcriptional output. Target selection, chromatin remodeling, and regulatory output are therefore separable properties coordinated by distinct HOXC13 domains.

## DISCUSSION

The HOX paradox exemplifies a broader challenge in understanding how TFs select specific target sites from the many occurrences of their cognate motifs in the genome^42–45^. This challenge is particularly apparent for pioneer TFs, which are often the first to engage a genomic element^40^ and whose binding is less constrained by pre-existing chromatin accessibility landscape or the co-binding of other TFs^5,46^. In this study, we reveal that the number of TTTA motifs is a strong predictor for binding of the pioneer TF HOXC13 that allows it to distinguish target sites from unbound motif occurrences. This preference for motif multiplicity also explains the limited overlap between HOXC10 and HOXC13 binding sites: HOXC13 preferentially occupies clusters of TTTA motifs, whereas HOXC10 favors accessible sites with few motifs. Because motif clusters are strongly enriched in inaccessible chromatin in NMP-derived MNs, HOXC13 predominantly binds inaccessible regions. Yet, HOXC13 does not have an intrinsic preference for inaccessible chromatin, and when normalizing for the motif count, HOXC13 is more likely to bind accessible than inaccessible regions. Thus, the binding pattern of the posterior HOX TFs HOXC10 and HOXC13 is not only shaped by chromatin accessibility, but also by their distinct preferences for homotypic motif clusters.

The mechanisms that drive the preference for different numbers of motifs remain unclear. While HOXA13 forms homo-dimers when bound to DNA^47^, disrupting homodimerization of HOXA13 primarily affects chromatin remodeling rather than genomic occupancy when tested in a different cellular state^48^. Instead, HOXC13 might be inefficient at scanning chromatin and often slide past single motif occurrences, so that it only stably binds to chromatin where multiple motifs are arranged next to each other, so that at least one motif is being recognized. For HOXC10, the decline in binding probability with increasing motif number, even in accessible chromatin, could reflect competition with other TFs, including endogenous HOX TFs, or differences in interactions with other DNA-binding TFs that prefer less AT-rich binding sites.

Paralog TFs can diversify their biological activity either by binding distinct target sites, or by having different regulatory outcomes at shared binding sites^6,49,50^. By systematically examining the role of their different protein domains, we show that posterior HOX TFs HOXC10 and HOXC13 combine both strategies. While the HD is mainly responsible for shaping the genome-wide binding pattern, protein regions outside the HD help determine the regulatory consequences of binding. Thus, our observations separate genomic targeting from regulatory activity downstream of binding. Only when both modalities are combined, does the resulting TF construct induce a global transcriptional response similar to full-length HOXC13. Our results also determine the importance of the N-terminal IDR of HOXC13 for chromatin remodeling. Both HOXC13 and HOXA13 interact with SWI/SNF chromatin remodelers, and recent work implicates SWI/SNF recruitment in HOX13-dependent chromatin accessibility^48,51^, suggesting that the HOXC13 N-terminus might promote remodeling through chromatin remodeler recruitment.

Differences in the dynamics of chromatin association offer a potential explanation for the distinct genomic targeting and regulatory outcomes of HOXC10 and HOXC13. A high frequency of binding to chromatin strongly correlates with the ability of HOXC13 and other chimeras containing the HOXC13 HD to bind to inaccessible chromatin. Posterior HOX TFs preferentially interact with their motif in the linker DNA^52^. We speculate that a high binding frequency helps HOXC13-HD containing TFs to capture motifs that are transiently exposed in the linker DNA, either due to transient unwrapping of nucleosomal DNA, also referred to as nucleosome breathing, or due to unbinding of the linker histone H1. On the other hand, HOXC13’s high fraction of long-lived binding events is not required for binding to inaccessible chromatin. Instead, long-lived binding events might increase the chances of a given binding event resulting in chromatin remodeling by providing more time to recruit co-factors such as chromatin remodelers. This interpretation is supported by a chimeric TF construct (HOXC10-13-10) that binds to inaccessible chromatin but has few long-lived events and fails to induce changes in chromatin accessibility.

Together, our findings shed light on the HOX paradox and identify mechanisms that diversify the activity of TFs with a shared core motif: Distinct but coordinated contributions of their protein domains lead to diverging genomic targeting, chromatin-binding dynamics, and regulatory activity.

## Limitations

Our study relies on exogenous expression of HOX TFs in the absence of endogenous expression of other HOX10/HOX13 paralogs. This allows us to clearly attribute observed differences to HOXC10 and HOXC13, yet in the developing embryo there might be additional mechanisms at play that diversify HOXC10 and HOXC13 behavior and rely on other posterior HOX TFs that are not expressed in our system. While fast-tracking results revealed comparable bound fractions for HOXC10 and HOXC13 in ESCs and NMPs, there might be some nuanced differences in the dynamics between the two cell types that were missed by performing the remaining measurements only in ESCs. Furthermore, although motif multiplicity is strongly associated with genomic occupancy, controlled manipulation of motif number and spacing will be needed to establish their causal contributions to target selection and distinguish possible mechanisms of motif-cluster recognition.

## METHODS

### Mouse embryonic stem cell culture

We maintained mouse embryonic stem cells (mESCs) on plates coated with 0.1% gelatin at 37°C and 5% CO₂ using the 2i medium formulation described by Bulajić et al. (2020). The medium contained Advanced DMEM/F12 and Neurobasal medium (1:1), 2.5% ESC-grade fetal bovine serum, N2, B27, 2 mM L-glutamine, 0.1 mM β-mercaptoethanol, 1,000 U/mL leukemia inhibitory factor, 3 µM CHIR99021, and 1 µM PD0325901.

We generated doxycycline-inducible mESC lines by inducible cassette exchange (ICE), following Iacovino et al. (2011) and Bulajić et al. (2020). We used Cre-mediated cassette exchange to insert one copy of a doxycycline-inducible transgene at the *Hprt* locus. Each transgene encoded wild-type HOXC10, wild-type HOXC13, or one of six HOXC10/HOXC13 chimeras with an N-terminal HaloTag. We built the chimeras by exchanging the N-terminal region, homeodomain, and C-terminal region between the parental proteins. Construct names list the parental origin of these regions in order; for example, HOXC10-13-10 contains the HOXC13 homeodomain and the HOXC10 N- and C-terminal regions. We assessed HaloTag fusion protein expression by labeling cells with a fluorescent Halo ligand.

### Neural differentiation and HOX induction

We adapted the spinal neural progenitor differentiation protocol of Gouti et al. (2014) and collected induced cultures on day 4. We seeded mESCs at 5 × 10³ cells/cm² on CellBIND dishes (Corning) coated with 0.1% gelatin. N2B27 medium contained Advanced DMEM/F12 and Neurobasal medium (Gibco) at a 1:1 ratio, supplemented with 1× N2, 1× B27, 2 mM L-glutamine, 40 µg/mL bovine serum albumin, and 0.1 mM 2-mercaptoethanol. We cultured cells with 10 ng/mL basic fibroblast growth factor until day 3 and added 5 µM CHIR99021 from day 2 to day 3. On day 3, we withdrew basic fibroblast growth factor and added 100 nM retinoic acid (RA) and 500 nM Smoothened agonist (SAG) to promote ventral spinal neural identity. We added 3 µg/mL doxycycline on day 3 to induce HOX expression and collected cells 24 h later. We used uninduced day-3 neuromesodermal progenitors (NMPs) as the ATAC-seq baseline and day-4 cultures treated with retinoic acid and SAG without doxycycline as the stage-matched RNA-seq control.

### Chromatin immunoprecipitation and sequencing

We dissociated day-4 cultures with TrypLE and crosslinked cells sequentially with approximately 2 mM disuccinimidyl glutarate (DSG) for 15 min and 1% formaldehyde for 10–15 min at room temperature. We quenched crosslinking with glycine and collected approximately 20–25 million cells per preparation. We lysed the cells in two successive buffers containing protease inhibitors and resuspended the recovered nuclei in sonication buffer. We sheared chromatin using a Diagenode Bioruptor Pico for ten cycles of 30 s on and 30 s off, then clarified the lysate by centrifugation.

We incubated sheared chromatin overnight at 4°C with protein G Dynabeads preloaded with 10 µg of rabbit polyclonal anti-HaloTag antibody (Promega, G9281). We washed the beads sequentially with sonication buffer, high-salt sonication buffer, lithium chloride wash buffer, and Tris–EDTA. We eluted the immunoprecipitated material in SDS-containing buffer and reversed crosslinks overnight at 65°C. After treatment with RNase A and proteinase K, we recovered DNA by phenol–chloroform–isoamyl alcohol extraction and ethanol precipitation. We prepared libraries with the NEBNext Ultra II DNA Library Prep Kit for Illumina (New England Biolabs, E7645) and sequenced them on an Illumina NovaSeq X with a nominal paired-end read length of 2 × 50 bp.

We analyzed three independent biological replicates for each parental protein and each of the six chimeras. The iHalo-NLS library, prepared using DSG and formaldehyde fixation, served as the negative control for peak calling in all eight conditions.

### ChIP-seq read processing and signal tracks

We aligned paired-end ChIP-seq reads to mm10 with Bowtie 2 v2.5.3 in very-sensitive local mode. We used SAMtools to correct mate-pair information, coordinate-sort alignments, remove duplicate alignments, and exclude reads mapping to the mitochondrial genome. We retained properly paired alignments with MAPQ ≥30, excluding unmapped, secondary, supplementary, and quality-control-failed alignments. The resulting BAM files were coordinate-sorted and indexed. We called peaks separately for each biological replicate using MACS2 v2.1.1 in paired-end BAM mode (BAMPE), with the mouse effective genome size setting, a q-value cutoff of 0.01, and the iHalo-NLS library as the control. We enabled summit calling and retained the default MACS2 duplicate filtering settings.

We generated replicate coverage tracks with deepTools bamCoverage v3.5.1 using 50 bp bins and normalization to reads per kilobase per million mapped reads (RPKM). For each condition, we converted the replicate bigWig files to bedGraph format, combined their intervals using BEDTools unionbedg v2.30.0, and summed the signal across replicates, treating unrepresented values as zero. We converted the summed signal to bigWig format using UCSC utilities.

### ATAC-seq library preparation and sequencing

We used the Active Motif ATAC-Seq Kit (53150) to isolate nuclei, tagment accessible chromatin, and purify, index, and amplify the resulting DNA. We sequenced libraries on an Illumina NovaSeq X with a nominal paired-end read length of 2 × 150 bp. We analyzed three independent biological replicates for each of five conditions: uninduced day-3 NMPs and day-4 cultures induced to express HOXC10, HOXC13, HOXC10-13-10, or HOXC13-13-10.

### ATAC-seq peak calling and signal tracks

We aligned paired-end ATAC-seq reads to mm10 with Bowtie 2 v2.5.3 in very-sensitive end-to-end mode, allowing a maximum fragment length of 2,000 bp. We processed and filtered the resulting alignments as described for ChIP-seq. We called peaks separately for each biological replicate using the same MACS2 settings described for ChIP-seq, except that we supplied no control library and disabled additional duplicate filtering (--keep-dup all), as duplicate alignments had already been removed during BAM processing.

For each condition, we combined and indexed the filtered replicate BAM files using SAMtools. We generated coverage tracks from the pooled BAM files with deepTools bamCoverage v3.5.1 using 10 bp bins and RPKM normalization. To define condition-level accessibility intervals, we concatenated and sorted the genomic coordinates from the replicate narrowPeak files and used BEDTools v2.30.0 to merge overlapping or directly adjacent intervals. The resulting interval set represented the union of replicate peaks.

### RNA extraction and sequencing

We extracted total RNA using the RNeasy kit (Qiagen). The sequencing core prepared unstranded, poly(A)-selected libraries using the Illumina TruSeq workflow. We sequenced libraries on an Illumina NovaSeq X with a nominal paired-end read length of 2 × 50 bp. We profiled undifferentiated mESCs, day-3 NMPs, day-4 uninduced cultures, and day-4 cultures expressing either parental protein or one of the six chimeras.

### Convolutional neural network analysis

A single multi-task CNN+attention model was trained to predict binding of HOXC10, HOXC13, and the six domain-swap chimeras from 1024 bp genomic windows; the label of each genomic window was assigned based on whether its center 256 bp overlaps a peak for the corresponding TF. The model was trained in two modes: in seq-only mode, only DNA sequence is used as input; in seq+chrom mode, both DNA sequence and pre-existing ATAC-seq accessibility — collected at the NMP stage — are used as input.

The model is composed of three parts: a convolutional tower that extracts local sequence features, a transformer encoderself-attention layer that enables global information exchange, and a prediction head (mainly linear layers) that outputs the bound/unbound label for each protein. The convolutional tower and self-attention block are shared across all eight protein tasks. After these two shared blocks, a single linear layer projects the resulting embedding into six domain-specific embedding vectors, each corresponding to one protein domain slot (domains 0, 1, and 2 correspond to HOXC10 N-, DBD-, and C-terminus, respectively; domains 4, 5, and 6 correspond to HOXC13 N-, DBD-, and C-terminus, respectively). For each of the eight prediction tasks, a fixed binary protein-coding mask zeroes out the domain embeddings that are not part of that task’s protein (e.g. HOXC10-10-13 = [1,1,0,0,0,1]). This masked, concatenated embedding is then passed through a final linear layer that outputs the task’s binding logit. In other words, all eight tasks share one embedding-generation backbone, but each task’s prediction is computed only from the domain embeddings that its chimera actually contains.

The model is trained with a binary cross-entropy loss. Each training region is weighted according to the number of unique proteins bound at that region, *n_b_*, using the following weighting formula:

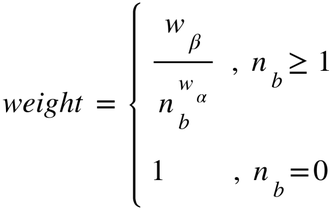

where *w_α_* and *w_β_* are tunable parameters. In this way, regions bound by only one or a few of the eight factors/chimeras contribute more to the gradient than regions bound by many of them. This prioritizes learning sequence features that discriminate specific factor binding over generic, shared binding signal.

For each of the eight tasks, training regions are drawn from several sources: 1) bound regions (i.e., each task’s own ChIP-seq peaks, with a small random coordinate jitter of up to +/- 103p applied to the peak centre); 2) protein-specific bound regions (i.e., for each task, the subset of its peaks that do not overlap any other task’s peaks; 3) random unbound (negative) regions, chosen outside any ChIP peak; 4) GC-content matched unbound regions (i.e., GC-content distribution matched with the positive regions). Because the eight tasks have different numbers of ChIP peaks, both the general bound set and the protein-specific bound set are first resampled to a common size (100,000) before building the rest of the negatives, so no single task’s peak count dominates the dataset. In each training batch, bound (positive), protein-specific bound, and unbound regions are sampled with probability 0.25/0.25/0.5 (for seq+chrom model training) and 0.15/0.15/0.7 (for sequence-only model training), respectively. Unbound regions were split about evenly between random and GC-matched windows, which is 0.25/0.25 and 0.35/0.35 of each batch respectively.

Chromosomes 3 and 17 were held out for validation, chromosomes 4 and 18 were held out for testing. All other chromosomes were used for training. Hyperparameters for both the sequence-only and seq+chrom model variants were selected via hyperparameter tuning.

Hyperparameters, including network width, attention configuration, domain-head size, dropout, learning-rate schedule and loss weighting, were tuned separately for each model with Ray Tune; the best-trial values are listed in the following table.

### Best-trial hyperparameters for the sequence-only and seq+chrom models

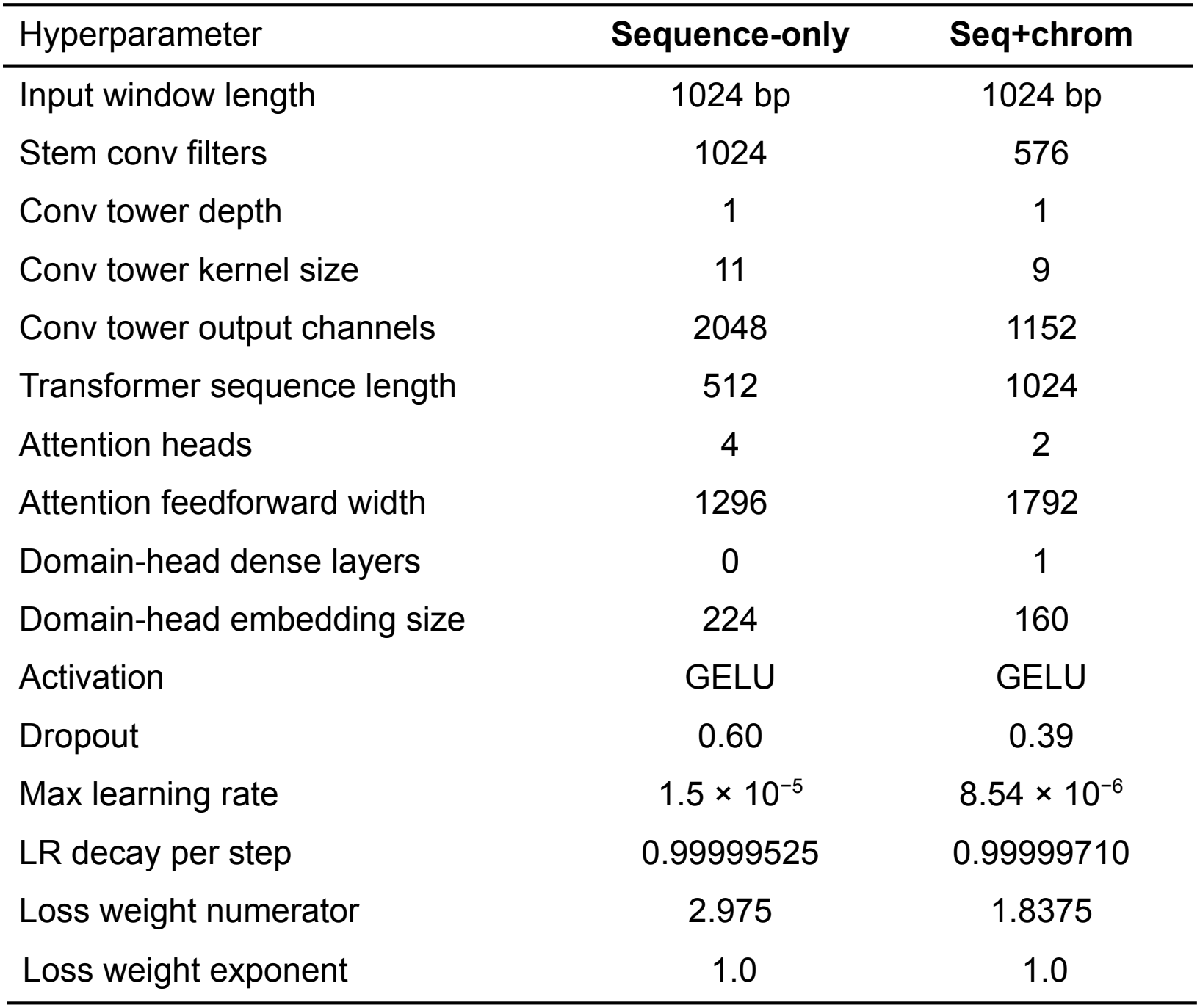

| Hyperparameter | **Sequence-only** | **Seq+chrom** |
|---|---|---|
| Input window length | 1024 bp | 1024 bp |
| Stem conv filters | 1024 | 576 |
| Conv tower depth | 1 | 1 |
| Conv tower kernel size | 11 | 9 |
| Conv tower output channels | 2048 | 1152 |
| Transformer sequence length | 512 | 1024 |
| Attention heads | 4 | 2 |
| Attention feedforward width | 1296 | 1792 |
| Domain-head dense layers | 0 | 1 |
| Domain-head embedding size | 224 | 160 |
| Activation | GELU | GELU |
| Dropout | 0.60 | 0.39 |
| Max learning rate | 1.5 × 10<sup>−5</sup> | 8.54 × 10<sup>−6</sup> |
| LR decay per step | 0.99999525 | 0.99999710 |
| Loss weight numerator | 2.975 | 1.8375 |
| Loss weight exponent | 1.0 | 1.0 |

auPRC was computed per task for both the sequence-only and seq+chrom models on the merged peak set from all eight tasks on the held-out test chromosomes (chr4, chr18) (baseline 20–28% per task; 72% for WT_13).Area under precision-recall curves (auPRC) values for each model are calculated over the merged peak set from all eight proteins on held-out test chromosomes (chr4, chr18). by …

### Neural network model interpretation

#### DeepLIFT

Nucleotide-resolution contribution scores were computed with DeepLIFT^53^, as implemented in Captum^54^ (v0.7.0), for both the sequence-only and the seq+chrom models. For each of the eight tasks, all of that task’s ChIP-seq peaks were resized to 1,024-bp windows centred on the peak midpoint. Scores were computed for the pre-sigmoid output (logit) of the corresponding task head, with multipliers multiplied by inputs (multiply_by_inputs=True). Each peak was scored against 10 reference sequences drawn at random from the mm10 genome, and the 10 resulting scores were averaged.

#### TF-MoDISco

Recurring sequence patterns with high contribution scores were identified with TF-MoDISco-lite^55^ (v2.5.2), run on the one-hot sequences and DeepLIFT scores of each task. The full 1,024-bp window was searched (-w 1024), with at most 50,000 seqlets per metacluster (-n 50000); all other parameters were left at their defaults. The patterns found were annotated by comparing them with the consensus motif archetypes of Vierstra et al.^56^ (motif-clustering v2.1beta).

#### Fi-NeMo

Individual instances of the TF-MoDISco motifs were mapped within each peak with Fi-NeMo^39^ (v0.41), using the DeepLIFT scores and the TF-MoDISco patterns of the same task. Hits were called over the full 1,024-bp window with default parameters.

#### Differential DeepLIFT

To find sequence features that separate the two wild-type factors, DeepLIFT was applied to the difference between the two task logits in the sequence-only model (logit_WT_13 − logit_WT_10, and the reverse). WT_13-specific peaks (209,283) were defined as WT_13 peaks that do not overlap any WT_10 peak, and WT_10-specific peaks (14,071) were defined the same way. Each set was scored with the matching differential output, using the same 1,024-bp windows and 10 random genomic references as above. TF-MoDISco was then run on each set with the parameters described above.

### Genomic intervals and sequencing signal

We used the mouse mm10 reference coordinate system. Where analyses were restricted to canonical nuclear chromosomes, we retained chromosomes 1–19, X, and Y. For ChIP-seq and ATAC-seq figures, we used condition-level peak sets and bigWig signal tracks. We classified a peak or window as accessible if it shared at least one base with a peak from the applicable baseline ATAC-seq set. For native peak overlaps, we required at least one shared base and used the number of query peaks as the denominator. We classified each chimera peak as overlapping HOXC10 only, HOXC13 only, both, or neither. In the reciprocal analysis, we calculated the fraction of each parental peak set that overlapped each chimera. These fractions describe peak-set recovery.

For heatmaps, we summarized signal in 10 bp bins across ±1 kb from each region center. We ranked peak sets for display by mean ChIP-seq signal in the central 500 bp. In parental displays, we ranked HOXC10-only and HOXC13-only sites by the corresponding factor’s signal and ranked shared sites by the mean of the two within-group percentile ranks. Chimera displays included up to 20,000 sites per construct from its ranked ChIP-seq set. For the four-track chimera displays, we ordered these sites by mean HOXC10 ChIP-seq signal in the central 500 bp. We applied the same row order to all tracks within a panel and used smoothing, contiguous row averaging, and color mapping only for display.

To assess parental ChIP-seq replicate concordance, we counted usable fragments by midpoint in the union of replicate peak intervals. We normalized counts to counts per million usable nuclear fragments, transformed them as log₂(1 + CPM), and calculated Pearson correlations. To compare condition-level parental signal, we measured mean bigWig signal in 500 bp windows centered on the disjoint union of the two parental peak sets and plotted log(1 + signal) in hexagonal bins.

### TTTA motif counts and binding probabilities

We counted exact TTTA matches on the forward mm10 reference sequence in 500 bp windows centered on ChIP-seq peak midpoints and in nonoverlapping 500 bp genomic background tiles. We excluded windows without a complete usable sequence and stratified both bound and background windows by overlap with day-3 uninduced ATAC-seq peaks. We calculated distributions among windows with at least one TTTA match, combined counts of 16 or more for display, and compared bound-site and background distributions within each accessibility class. We ordered the motif-count heatmap by TTTA count.

For each factor and accessibility class, we calculated binding probability as the fraction of eligible windows in a TTTA-count bin that overlapped a window centered on a ChIP-seq peak for that factor. We centered accessible windows on baseline ATAC-seq peak midpoints and sampled inaccessible candidates without replacement from genomic tiles that did not overlap the accessible windows. We matched candidate counts before sequence and zero-motif filtering and omitted bins with fewer than 50 eligible windows.

### Comparison with published rostral motor neurons

We used published embryoid body-derived rostral motor neuron datasets from Bulajić et al. (2020; GEO GSE142379). We counted TTTA matches in 500 bp windows centered on accessible intervals or HOX peaks, as appropriate. For the main comparison of accessible-window motif distributions, we used the published embryoid body accessibility intervals (GSM4226426). For supplementary binding-probability analyses, we used the processed pre-induction rostral ATAC-seq peak set. We matched the number of eligible motif-containing inaccessible windows across contexts by subsampling.

To assess peak retention, we scored each NMP-derived HOX peak for overlap with an ATAC-seq peak in each context and with a rostral ChIP-seq peak for the same factor. We summarized retention by rostral accessibility for HOXC10 sites that were accessible in NMPs and HOXC13 sites that were inaccessible in NMPs. We calculated percent retention using all NMP-derived peaks in the corresponding transition class as the denominator.

### Domain contributions to baseline accessibility

For each construct, we ranked ChIP-seq peaks by mean signal and measured mean pre-induction ATAC-seq signal in central 500 bp windows at up to 20,000 peaks. We plotted accessibility as log₂(1 + mean ATAC-seq signal) and fit an ordinary least-squares model with the median transformed accessibility per construct as the response. Three binary predictors encoded the parental origin of the N-terminal region, homeodomain, and C-terminal region. We measured each domain’s contribution as the decrease in R² upon removing its predictor from the full additive model and reported residual variation as 1 − R².

### Accessibility changes after induction

We calculated changes in accessibility by subtracting day-3 uninduced ATAC-seq signal from day-4 induced signal at the same genomic coordinates. Heatmaps show the signed difference per bin, and mean profiles summarize signal across selected sites at each position relative to the peak center. For the three-way comparison, we measured profiles for HOXC13 and both chimeras at HOXC13 loci that overlapped both chimera peak sets. For each pairwise comparison, we used HOXC13 loci that overlapped the corresponding chimera peak set. We calculated both changes against the same baseline and computed Spearman’s rank correlation across all jointly bound loci, including points outside the plotted axis limits.

For the threshold analysis, we measured mean ATAC-seq signal in a 500 bp window centered on each ChIP-seq peak midpoint. We divided the summed signal by the full window length, treating bases without recorded coverage as zero. We evaluated induced-minus-baseline changes using thresholds of >10, >20, and >30 RPKM. For HOXC13, we analyzed both the full peak set and the 20,000 peaks with the highest mean HOXC13 ChIP-seq signal over the original peak intervals. For HOXC13-13-10, we analyzed all peaks because the set contained fewer than 20,000. For each peak set and cutoff, we divided the number of peaks that exceeded the cutoff by the total number of peaks in that set, regardless of baseline accessibility.

### RNA-seq analysis

We aligned paired-end reads to mm10 with STAR v2.7.7a (Dobin et al., 2013) and generated coordinate-sorted BAMs with intron-motif strand annotation. We used featureCounts (Subread v1.6.3; Liao et al., 2014) to summarize exon counts by gene identifier using the UCSC mm10 Ensembl annotation.

We modeled differential expression in DESeq2 (Love et al., 2014) with condition as the design variable. Developmental marker and *Hoxc* heatmaps show gene-level log₂ fold changes relative to undifferentiated mESCs. When multiple gene identifiers mapped to the same displayed symbol, we used the identifier with the highest mean normalized count. We used the day-4 uninduced cultures as the reference for induction contrasts.

For principal component analysis, we selected the 500 most variable genes across all 32 libraries from the DESeq2 variance-stabilized count matrix. We centered each gene across samples without scaling to unit variance and obtained principal components by singular value decomposition. The analysis included undifferentiated mESCs, day-3 NMPs, day-4 uninduced controls, and all induced conditions.

### Fluorescence activated cell sorting

FACS experiments were performed to confirm induction of Halo-HOX constructs integrated at the *HPRT* locus and measure expression levels. Cells were differentiated to NMPs in 6-well plates as described above. They were treated with RA, SAG and 3 ug/mL doxycycline for 24 h, and then labeled with N2B27 medium containing 100 nM JF549 for 30 min. After washing three times with 1 mL 1x PBS, cells were dissociated by addition of 250 ul TryPLE and incubated for 2 min at room temperature. 750 ul of feeder’s media (CTS^TM^ KnockOut^TM^ DMEM with 10% fetal bovine serum (FBS) and 2 mM L-Glutamine) were added to stop dissociation, and single-cell suspensions were generated by repeated pipetting.

JF549 Fluorescence was excited with the 561 nm laser on a Sony SH800S Cell Sorter, and resulting FCS files were analyzed with FlowJo version v5.00000.

### Preparation of cells for imaging

24-well or 6-well Cellvis glass-bottom plates (#1.5 cover glass) were coated with MilliporeSigma^TM^ Chemicon^TM^ Human Plasma Fibronectin Purified Protein (diluted to 0.01 mg/mL in 1x PBS) for 30 min at 37 °C before cells were plated.

For experiments in mESCs, 100,000 cells were plated per well of a Fibronectin-coated 24-well glass-bottom plate into 2i medium containing 3 ug/mL doxycycline. Cells were labeled and imaged 16-24 hours later. For experiments in NMP-derived MNs, 150,000 ESCs were plated per well of a Fibronectin-coated 6-well glass-bottom plate, and cells were differentiated into NMPs as described above. On day 3 of the differentiation, cells were induced with RA, SAG and 3 ug/mL doxycycline for 24 h, and then labeled and imaged.

Prior to imaging, cells were labeled with different combinations of JF dyes^57–59^ (see below). The dye was diluted in 2i medium for experiments in ESCs and in N2B27 with 0.1 uM RA and 0.5 uM SAG for experiments in NMPs. Cells were labeled for 20-30 min at 37 °C and washed three times with 500 ul (ESCs) or 1 mL (NMPs) 1x PBS. For imaging, FluoroBrite^TM^ DMEM-based medium was added to the cells (for ESCs: Fluorobrite^TM^ DMEM with 15% FBS, 0.1 mM Beta-Mercaptoethanol, 2 mM L-Glutamine, 1x MEM Non-Essential Amino Acids (NEAA), 1x EmbryoMax® Nucleosides, 1x Penicillin-Streptomycin, 10^3^ units/mL LIF; for NMPs: Fluorobrite^TM^ DMEM with 1x N2 and B27, 1x GlutaMAX^TM^ Supplement, 0.1 mM Beta-Mercaptoethanol and 45 µg/mL BSA for NMPs). All live-cell imaging experiments were performed at 37°C and 5% CO_2_.

### Fast Single-Molecule Tracking

Fast-tracking experiments were performed to estimate the percentages of chromatin-bound and freely diffusing molecules. Cells were simultaneously labeled with 2.5 - 10 nM PA-JF646^58^ to visualize individual molecules and 100 nM JF549^59^ or JFx554^57^ to estimate nuclear levels of the respective expressed protein. All cell lines expressing HOX TFs were labeled with 10 nM PA-JF646, whereas 2.5 nM were used for the Halo-NLS control and 5 nM for the H2B-Halo control to reach a density of labeled single molecules optimal for tracking.

Single-molecule imaging was performed on a custom-built microscope with highly inclined and laminated optical sheet (HILO) illumination^60^ with a 1.5 mm slit^61^, lasers emitting at 405 nm, 488 nm, 561 nm and 637 nm, a Nikon CFI SR HP Plan Apo 100x silicone-oil immersion lens (NA=1.35) and three Photometrics Prime 95B cameras^62^. The microscope was controlled with Micro-Manager 2.0.3^63^. Cameras were read out in 16-bit format with a 150 × 200 pixel region centered on the nucleus of each cell. To photo-activate and follow individual molecules at high temporal resolution, cells were continuously and simultaneously excited with a 405 nm laser (0.02 - 1 W/cm^2^) to photo-activate the PAJF646 dye and with a 637 laser (4,000 W/cm^2^) to visualize the photoactivated molecules. 6,000 frames were acquired with continuous illumination and an exposure time of 10 ms (100 Hz). The intensity of the 405 laser was adjusted for each movie to achieve comparable density of photoactivated single molecules. Every 500 frames, one image each was acquired with the 488 nm (4 W/cm^2^, 50 ms exposure time) and 561 nm (0.5 W/cm^2^, 20 ms exposure time) lasers, to image the H2B-GFP marker and estimate the nuclear intensity of the TF of interest from the JF549/JFx554 stain respectively. For each replicate, 10 nuclei were imaged per cell line.

Individual molecules were detected and linked into trajectories with the FIJI trackmate plugin (v7.12.1)^64^. The images in the JF549/JFx554 channel taken during the duration of the acquisition were max-projected and used to manually segment nuclei with Cellpose (v3.1.1.2)^65^. Trajectories outside the nuclear masks were discarded, and the average JF549/JFx554 intensity per pixel of each nucleus was measured. Nuclear trajectories were analyzed with the saSPT package (v0.4.0)^66^. 0.1 um^2^s^−1^ was used as a threshold to distinguish bound molecules (below threshold) from freely diffusing ones (above threshold). Two-sided Welch’s t-tests were performed to test whether differences in the bound fraction were statistically significant, and the Holm-Bonferroni method was used to correct for multiple testing.

### Slow single-molecule tracking - widefield

Slow single molecule tracking experiments were acquired on the same system as the fast single-molecule tracking, this time orienting the excitation beam in widefield configuration to measure the percentages of short- vs long-lived chromatin-binding events. Cells were simultaneously labeled with 10 - 20 nM PA-JF646 to visualize individual molecules and 100 nM JF549 to estimate nuclear levels of the respective expressed protein. All cell lines expressing HOX TFs were labeled with 20 nM PA-JF646, whereas 10 nM were used for the H2B-Halo control.

To photo-activate and follow individual molecules, cells were continuously and simultaneously excited with a 405 nm laser (0.01 - 0.7 W/cm^2^) to photo-activate the PAJF646 dye and with a 637 laser (200 W/cm^2^) to visualize the photoactivated molecules. 600 frames were acquired with a long exposure time of 500 ms (2 Hz) to motion-blur diffusing molecules and only detect chromatin-bound molecules. Cameras were read out in 16-bit format with a 650 × 650 pixel region. The intensity of the 405 laser was adjusted for each movie to achieve comparable density of photoactivated molecules. Before the first and after the last frame in the 637 nm channel, one image each was acquired with the 488 nm (4 W/cm^2^, 20 ms exposure time) and 561 nm (0.45 W/cm^2^, 100 ms exposure time) lasers, to image the H2B-GFP marker and estimate the nuclear intensity of the TF of interest from the JF549 stain respectively. For each replicate, 8 fields of view were imaged per cell line.

Individual molecules were linked into trajectories as described above for fast single-molecule tracking experiments, and trajectories with more than 50% of detections outside the nuclear masks were discarded. We used the remaining trajectories to generate survival curves and calculated which percentage of trajectories was at least 2.5 s long to get a percentage of the long-lived trajectories. Two-sided Welch’s t-tests were performed to test whether differences in the resulting percentage of long-lived trajectories were statistically significant, and the Holm-Bonferroni method was used to correct for multiple testing.

### Slow-tracking - HILO

Slow-tracking experiments in HILO configuration were performed to measure the residence time of long-lived chromatin-binding events. Cells were simultaneously labeled with 5 - 20 pM JFx650 to visualize individual molecules and 100 nM JF549 to estimate nuclear levels of the respective expressed protein.

Single-molecule imaging was performed on a custom-built microscope with the same setup as described for fast-tracking experiments above, including the HILO illumination. Cameras were read out in 16-bit format with a 150 × 400 pixel region centered on the nucleus of each cell. Cells were excited with a 637 nm laser at low laser power to limit photo-bleaching (60 W/cm^2^) and high exposure time to motion-blur diffusing molecules and only detect chromatin-bound molecules. 600 frames were acquired with an exposure time of 500 ms (2 Hz). Before the first and after the last frame in the 637 nm channel, one image each was acquired with the 488 nm (28 W/cm^2^, 100 ms exposure time) and 561 nm (0.7 W/cm^2^, 100 ms exposure time) lasers, to image the H2B-GFP marker and estimate the nuclear intensity of the TF of interest from the JF549 stain respectively. 5-20 fields of view were imaged per replicate.

Trajectories corresponding to nuclear molecules were generated as described above for slow single-molecule tracking experiments in widefield configuration. Trajectories shorter than 4 frames were discarded, as described previously by Hansen et al.^67^. We used the remaining trajectories to generate survival curves and performed bi-exponential fitting to P(t)=A1*e-^k1t^ + A2*e^−k2t^, where P is the percentage of trajectories that survive until time t, k1 and k2 are the fast and slow rates of trajectories decaying (commonly interpreted as the rates of unbinding for unspecific and specific binding events respectively^68^), and A1 and A2 are the fractions of molecules that follow rates k1 and k2 respectively. The residence time of long-lived events was inferred from 1/k2. Since the inferred residence times were comparable for H2B and the tested HOX constructs, we did not perform bleaching correction with the H2B control and rather reported the inferred times for all constructs. Two-sided Welch’s t-tests were performed to test whether differences in the resulting residence times were statistically significant, and the Holm-Bonferroni method was used to correct for multiple testing.

### Fluorescence recovery after photobleaching - quick recovery

FRAP experiments characterizing the quick recovery after bleaching were performed as a complementary measure to determine the extent of diffusing and fast-recovering bound molecules.

Cells were labeled with 100 nM JFx650. FRAP experiments were performed on a Nikon Ti2-Eclipse microscope equipped with a Yokogawa CSU-X1 Spinning Disk Unit, a FRAP module, a Photometrics Prime 95 camera and a Plan Apo VC 100x oil immersion lens (NA=1.4).

The camera was read out in 16-bit format with a 512 × 512 pixel region. A single plane was acquired per movie, and cells were excited with the 488 nm laser (20% power, 100 ms exposure) to image the H2B-GFP marker and with the 640 nm laser (30% power, 100 ms exposure) to image the JFx650–stained Halo-tagged factors. 5 images in each channel were acquired before bleaching with the 405 laser of the FRAP module (20% power, 50 ms dwell time). In each movie, we bleached a single spot to minimize the delay between bleaching and acquiring the first image after bleaching. Nuclei were followed for a minute after bleaching, with the first 25 images in each channel captured every 200 ms, followed by 26 images captured every second and then 16 images captured every two seconds. 30 fields of view were imaged per replicate.

We used FIJI to quantify the intensity in the Halo channel for the duration of the movie. The coordinates of the bleached region of interest (ROI) were exported from the microscope for analysis. Since H2B-GFP shows very little recovery throughout, we used the GFP channel to manually translate the ROI to match the bleached H2B-GFP area for the duration of the movie, and thus correct for cell or chromatin motion during acquisition. We also defined a control non-bleached ROI of matching size in the same nucleus to estimate baseline photo-bleaching from the image acquisition, and an ROI outside any nucleus to estimate the background fluorescence signal. At each frame, we computed the average intensity value across each of the three ROIs (bleached spot, non-bleached nuclear control, background region control). The background signal was subtracted from the intensity measured for both the bleached and non-bleached ROIs, and the background-subtracted values for both ROIs were normalized to their respective averages in the five frames acquired before bleaching. The resulting normalized intensity at the bleached ROI was divided by the normalized intensity at the non-bleached ROI to compensate for baseline photo-bleaching during acquisition, and then averaged across all movies taken for a given cell line. To compare multiple replicates, we averaged and plotted the curves from each replicate.

We then performed bi-exponential fitting and bootstrapping^69^ analysis. For each cell line, we ran a total of 1,000 bootstrap iterations. In each iteration, we randomly picked curves from the cell line dataset across all replicates, matching the total number of curves acquired and allowing picking the same curve more than once. We then fitted the average recovery curve from the resampled dataset to the following bi-exponential: F(t)=C+A1*e^(1–k1*t)^+A2*e^(1–k2*t)^, where F is the fluorescence at time t, C a constant that combines the bleaching depth with recovery before taking the first image, A1 the fraction of fluorescence recovering with rate k1 and A2 the fraction of fluorescence recovering with rate k2. k1 was enforced to be higher than k2, so that k1 describes the rate of quick and k2 the rate of slow fluorescence recovery. Iterations where the fit failed to converge, where any of the rates k1 or k2 was estimated to be 0 and where C+A1+A2>1.5 were discarded. Parameters from the remaining iterations were reported in violin plots and used for statistical testing. For statistical testing, the difference between the parameters of two cell lines was calculated across all pairwise comparisons of the bootstrapping iterations (1,000 x 1,000). The fraction of differences bigger and smaller than 0 was calculated, and the lower of the two fractions was multiplied with two to estimate a p-value. The Holm-Bonferroni method was used to account for multiple testing and calculate adjusted p-values.

### Fluorescence recovery after photobleaching in fixed cells

FRAP experiments in fixed cells were performed to estimate bleaching depths in the absence of recovery by diffusing molecules. Cells were plated, induced and labeled as described above for quick recovery FRAP experiments. After labeling, cells were fixed with 4% paraformaldehyde in 1x PBS for 10 min at room temperature. Cells were washed three times with 500 ul 1x PBS for two minutes each, and 500 ul of PBS were added for imaging.

Cells were imaged as described above for quick recovery FRAP experiments. However, after bleaching, only 5 images were acquired per channel (acquisition every 200 ms). 45 fields of view with a single bleached area were acquired per cell line. Intensity in the Halo channel was measured and normalized as described above, and all 45 bleached areas were averaged to estimate the bleaching depth.

### Fluorescence recovery after photobleaching - slow recovery

Slow recovery FRAP experiments were performed to characterize long-lived binding events that SMT could not resolve due to limitations by photo-bleaching.

Cells were labeled with 100 nM JFx650 and imaged on the same microscope setup as described above for measuring the quick recovery after FRAP. The same laser intensities and exposure times as described above were used, only the dwell time of the 405 laser of the FRAP module used for bleaching was increased to 100 ms. We bleached a single spot in multiple nuclei for each movie. Nuclei were followed for roughly 20 minutes after bleaching, with 16 images in each channel captured every 2 s, followed by 121 images captured every 10 s. FRAP movies were analyzed as described above for the quick recovery, but with some adjustments. Since nuclei moved in x, y and z direction during the roughly 20 min acquisition, we used the bleached area in the GFP channel to manually translate the exported ROIs at each frame to match the bleached H2B-GFP area for the duration of the movie, and thus correct for cell or chromatin motion during acquisition. Movies where all bleached ROIs in the H2B-GFP channel moved out of the focal plan during the duration of the movie were discarded. Likewise, ROIs that recovered quickly in the GFP channel, presumably because they moved out of the focal plane, were discarded and not considered for further analysis. Fluorescence intensity was background-substracted, normalized to the pre-bleach intensity and compensated for baseline photobleaching as described above. For each bleached ROI, we defined a control non-bleached ROI in the same nucleus. Bootstrapping analysis was performed as described above, but the average resampled curves were fit to the following tri-exponentiall: F(t)=C+A1*e^(1–k1*t)^+A2*e^(1–k2*t)^+A3*e^(1–k3*t)^, where F is the fluorescence at time t, C a constant that combines the bleaching depth with recovery before taking the first image, A1 the fraction of fluorescence recovering with rate k1, A2 the fraction of fluorescence recovering with rate k2 and A3 the fraction of fluorescence recovering with rate k3. The rates k1 and k2 were restricted based on the quick FRAP recovery results: For every bootstrap iteration, values for k1 and k2 were randomly picked from one of the bootstrap iterations from analyzing the FRAP quick recovery described above. Values for k1 and k2 were allowed to vary within +/- one standard deviation around the picked value, as estimated from the bootstrap analysis of the quick recovery. k3 was enforced to be higher than k2, so that k3 represents the rate of slow FRAP recovery. Iterations where the fit failed to converge, where the rate k3 was estimated to be 0 and where C+A1+A2+A3>1.5 were discarded. Parameters from the remaining iterations were reported in violin plots and used for statistical testing. Statistical testing was performed as described above.

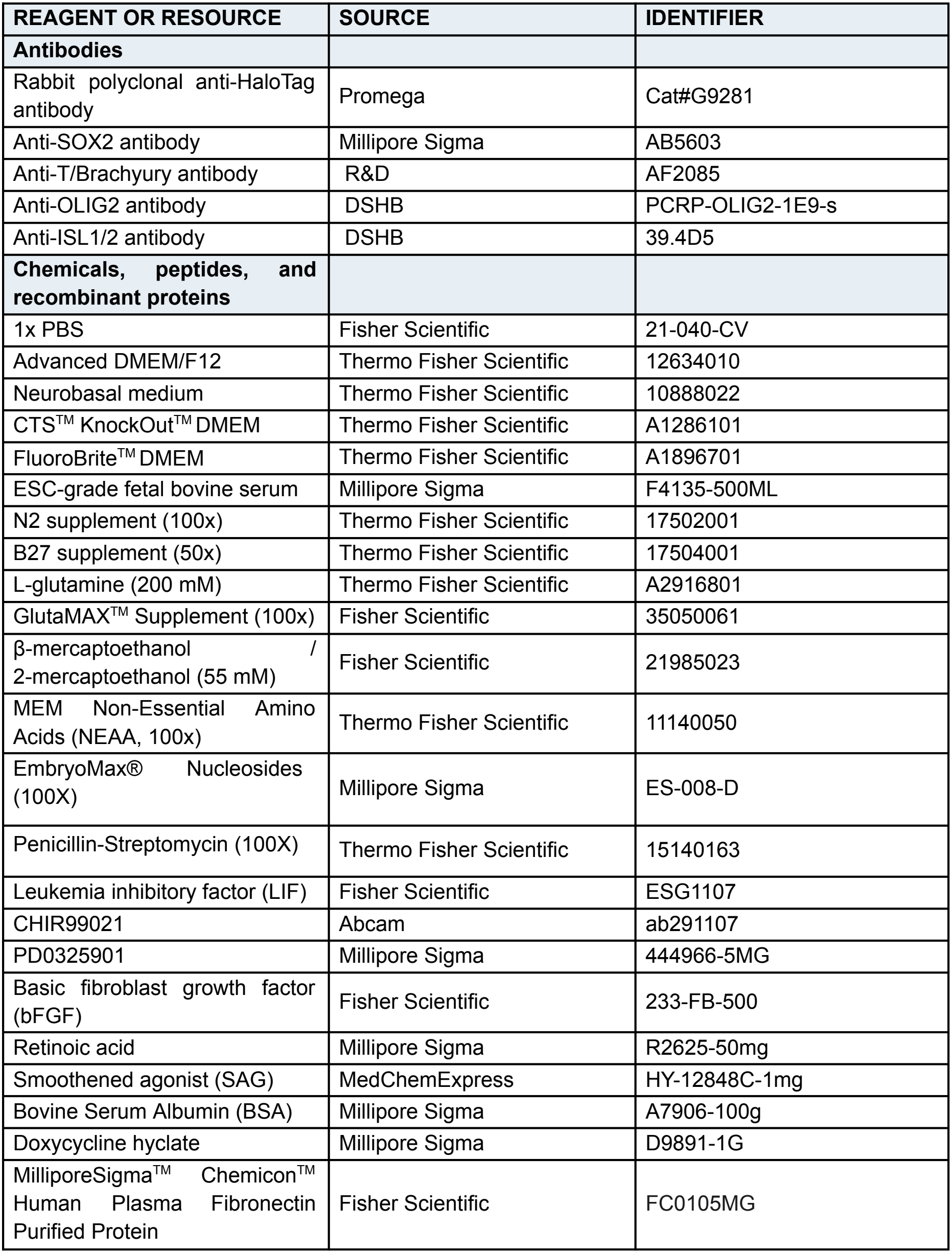
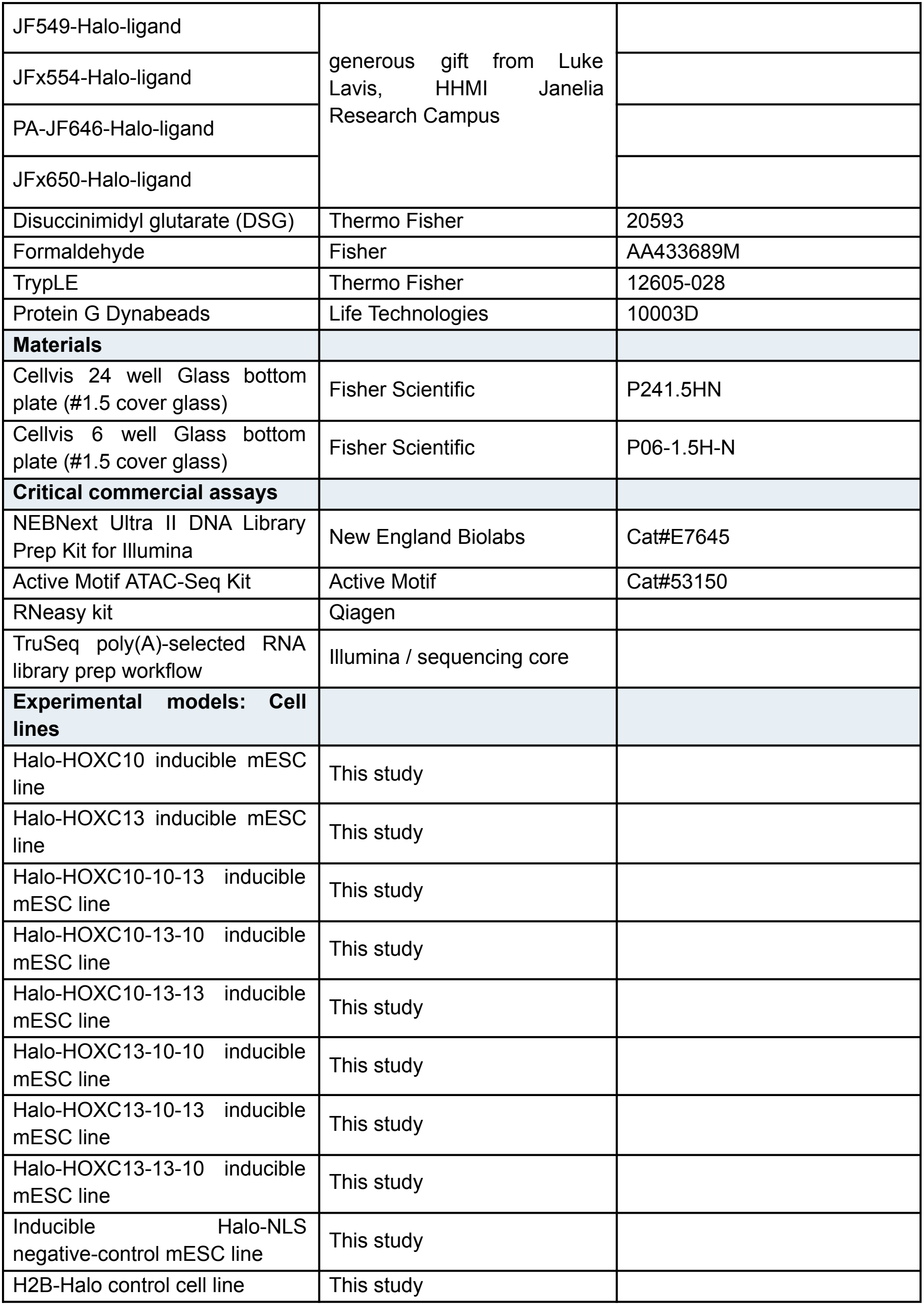
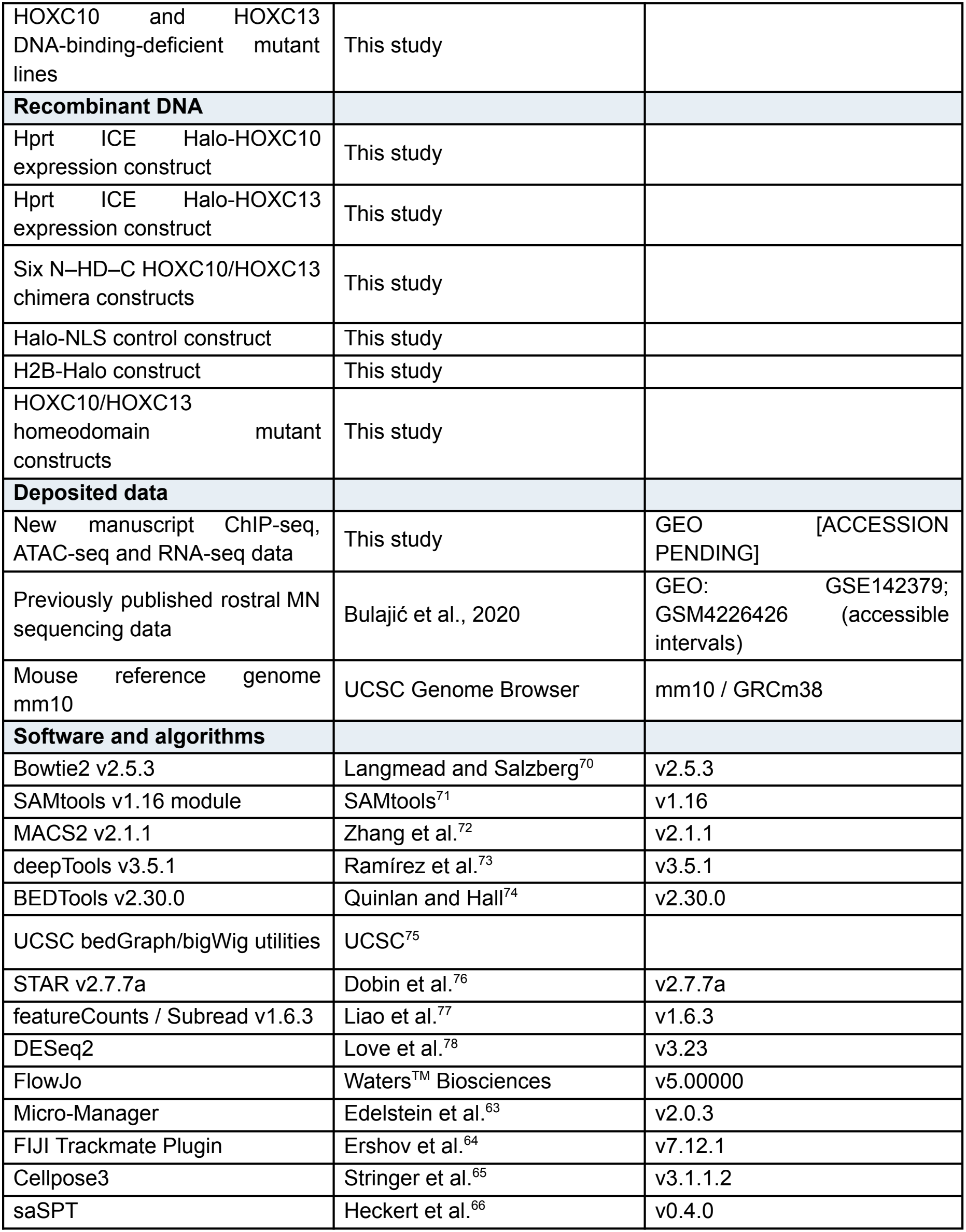

| **REAGENT OR RESOURCE** | **SOURCE** | **IDENTIFIER** |
|---|---|---|
| **Antibodies** |  |  |
| Rabbit polyclonal anti-HaloTag antibody | Promega | Cat#G9281 |
| Anti-SOX2 antibody | Millipore Sigma | AB5603 |
| Anti-T/Brachyury antibody | R&D | AF2085 |
| Anti-OLIG2 antibody | DSHB | PCRP-OLIG2-1E9-s |
| Anti-ISL1/2 antibody | DSHB | 39.4D5 |
| **Chemicals, peptides, and recombinant proteins** |  |  |
| 1x PBS | Fisher Scientific | 21-040-CV |
| Advanced DMEM/F12 | Thermo Fisher Scientific | 12634010 |
| Neurobasal medium | Thermo Fisher Scientific | 10888022 |
| CTS<sup>TM</sup> KnockOut<sup>TM</sup> DMEM | Thermo Fisher Scientific | A1286101 |
| FluoroBrite<sup>TM</sup> DMEM | Thermo Fisher Scientific | A1896701 |
| ESC-grade fetal bovine serum | Millipore Sigma | F4135-500ML |
| N2 supplement (100x) | Thermo Fisher Scientific | 17502001 |
| B27 supplement (50x) | Thermo Fisher Scientific | 17504001 |
| L-glutamine (200 mM) | Thermo Fisher Scientific | A2916801 |
| GlutaMAX<sup>TM</sup> Supplement (100x) | Fisher Scientific | 35050061 |
| β-mercaptoethanol / 2-mercaptoethanol (55 mM) | Fisher Scientific | 21985023 |
| MEM Non-Essential Amino Acids (NEAA, 100x) | Thermo Fisher Scientific | 11140050 |
| EmbryoMax® Nucleosides (100X) | Millipore Sigma | ES-008-D |
| Penicillin-Streptomycin (100X) | Thermo Fisher Scientific | 15140163 |
| Leukemia inhibitory factor (LIF) | Fisher Scientific | ESG1107 |
| CHIR99021 | Abcam | ab291107 |
| PD0325901 | Millipore Sigma | 444966-5MG |
| Basic fibroblast growth factor (bFGF) | Fisher Scientific | 233-FB-500 |
| Retinoic acid | Millipore Sigma | R2625-50mg |
| Smoothened agonist (SAG) | MedChemExpress | HY-12848C-1mg |
| Bovine Serum Albumin (BSA) | Millipore Sigma | A7906-100g |
| Doxycycline hyclate | Millipore Sigma | D9891-1G |
| MilliporeSigma<sup>TM</sup> Chemicon<sup>TM</sup> Human Plasma Fibronectin Purified Protein | Fisher Scientific | FC0105MG |
| JF549-Halo-ligand | generous gift from Luke Lavis, HHMI Janelia Research Campus |  |
| JFx554-Halo-ligand |  |  |
| PA-JF646-Halo-ligand |  |  |
| JFx650-Halo-ligand |  |  |
| Disuccinimidyl glutarate (DSG) | Thermo Fisher | 20593 |
| Formaldehyde | Fisher | AA433689M |
| TrypLE | Thermo Fisher | 12605-028 |
| Protein G Dynabeads | Life Technologies | 10003D |
| **Materials** |  |  |
| Cellvis 24 well Glass bottom plate (#1.5 cover glass) | Fisher Scientific | P241.5HN |
| Cellvis 6 well Glass bottom plate (#1.5 cover glass) | Fisher Scientific | P06-1.5H-N |
| **Critical commercial assays** |  |  |
| NEBNext Ultra II DNA Library Prep Kit for Illumina | New England Biolabs | Cat#E7645 |
| Active Motif ATAC-Seq Kit | Active Motif | Cat#53150 |
| RNeasy kit | Qiagen |  |
| TruSeq poly(A)-selected RNA library prep workflow | Illumina / sequencing core |  |
| **Experimental models: Cell lines** |  |  |
| Halo-HOXC10 inducible mESC line | This study |  |
| Halo-HOXC13 inducible mESC line | This study |  |
| Halo-HOXC10-10-13 inducible mESC line | This study |  |
| Halo-HOXC10-13-10 inducible mESC line | This study |  |
| Halo-HOXC10-13-13 inducible mESC line | This study |  |
| Halo-HOXC13-10-10 inducible mESC line | This study |  |
| Halo-HOXC13-10-13 inducible mESC line | This study |  |
| Halo-HOXC13-13-10 inducible mESC line | This study |  |
| Inducible Halo-NLS negative-control mESC line | This study |  |
| H2B-Halo control cell line | This study |  |
| HOXC10 and HOXC13 DNA-binding-deficient mutant lines | This study |  |
| **Recombinant DNA** |  |  |
| Hprt ICE Halo-HOXC10 expression construct | This study |  |
| Hprt ICE Halo-HOXC13 expression construct | This study |  |
| Six N–HD–C HOXC10/HOXC13 chimera constructs | This study |  |
| Halo-NLS control construct | This study |  |
| H2B-Halo construct | This study |  |
| HOXC10/HOXC13 homeodomain mutant constructs | This study |  |
| **Deposited data** |  |  |
| New manuscript ChIP-seq, ATAC-seq and RNA-seq data | This study | GEO [ACCESSION PENDING] |
| Previously published rostral MN sequencing data | Bulajić et al., 2020 | GEO: GSE142379; GSM4226426 (accessible intervals) |
| Mouse reference genome mm10 | UCSC Genome Browser | mm10 / GRCm38 |
| **Software and algorithms** |  |  |
| Bowtie2 v2.5.3 | Langmead and Salzberg<sup>70</sup> | v2.5.3 |
| SAMtools v1.16 module | SAMtools<sup>71</sup> | v1.16 |
| MACS2 v2.1.1 | Zhang et al.<sup>72</sup> | v2.1.1 |
| deepTools v3.5.1 | Ramírez et al.<sup>73</sup> | v3.5.1 |
| BEDTools v2.30.0 | Quinlan and Hall<sup>74</sup> | v2.30.0 |
| UCSC bedGraph/bigWig utilities | UCSC<sup>75</sup> |  |
| STAR v2.7.7a | Dobin et al.<sup>76</sup> | v2.7.7a |
| featureCounts / Subread v1.6.3 | Liao et al.<sup>77</sup> | v1.6.3 |
| DESeq2 | Love et al.<sup>78</sup> | v3.23 |
| FlowJo | Waters<sup>TM</sup> Biosciences | v5.00000 |
| Micro-Manager | Edelstein et al.<sup>63</sup> | v2.0.3 |
| FIJI Trackmate Plugin | Ershov et al.<sup>64</sup> | v7.12.1 |
| Cellpose3 | Stringer et al.<sup>65</sup> | v3.1.1.2 |
| saSPT | Heckert et al.<sup>66</sup> | v0.4.0 |

## DATA AND CODE AVAILABILITY

All code used for analysis will be uploaded to Github and can be found under https://github.com/timotheelionnet/HOX_single_molecule_tracking_analysis_code. All imaging data will shortly be shared on Zenodo (10.5281/zenodo.24689039). All sequencing data will be shared on GEO [ACCESSION PENDING].

## ACKNOWLEDGMENTS

We would like to thank all members of the Lionnet, Mazzoni and Mahony labs for their continued support and feedback. We would like to thank Christa Buecker for insightful comments on the initial manuscript, Andrew Bazley for technical help with setting up FRAP experiments and Luke Lavis (HHMI Janelia Research Campus) for generously providing Janelia Fluor dyes. We also thank NYU Grossman School of Medicine’s Genome Technology Center (RRID: SCR_017929) for sequencing services and the High-Performance Computing Facility of the Center for Health Informatics and Bioinformatics at the NYU Grossman School of Medicine for compute resources. HT is supported by a Senior Fellowship of the Charles H. Revson Foundation. TL, EOM and SM are supported by NIH grant R01NS149716, SM is also supported by R35GM144135.

